# Experience-dependent modulation of spontaneous and stimulus-associated locomotion in head-fixed mice

**DOI:** 10.64898/2026.11.30.770356

**Authors:** Tahoura Mohammadi Ghohaki, Pratik S Paranjape, Samsoon Inayat

**Author notes:** Corresponding author, Address: 4505 S Maryland Pkwy, Las Vegas, NV 89154.

## Abstract

Head-fixed behavioral paradigms permit precise measurement of locomotor state transitions, but it remains unclear how spontaneous, stimulus-evoked, and cue-associated locomotion become organized across repeated experience within the same preparation. We used a non-motorized wheel to quantify locomotor behavior in five head-fixed mice across repeated wheel exposure, air-induced running (AIR) training, and tone-AIR training. Rotary-encoder signals were used to measure locomotor engagement, movement direction, and movement magnitude as fraction moving, forward locomotor fraction, and path speed, respectively. Linear mixed-effects models examined whole-session changes, within-session dynamics, and event- and cycle-aligned transitions. Across repeated wheel exposure, all three measures increased across days, whereas fraction moving and forward locomotor fraction declined within sessions. The within-session speed profile shifted from decreasing during early exposure to increasing during later exposure. Within this phase, the synchronization red-LED was behaviorally non-neutral, as its onset reduced forward locomotor fraction and path speed. During air training, air onset rapidly increased locomotor engagement, forward-directed movement, and speed, whereas air offset initiated recovery toward a low pre-air baseline. No anticipatory locomotor increase occurred before the next air delivery. Across air-training sessions, locomotion decreased during baseline and late air-off periods, while early air-on forward locomotion was enhanced. During tone-air training, tone onset produced a small, transient modulation before air delivery, whereas air onset remained the dominant transition. Tone-air organization varied more clearly within sessions than across training days. These findings establish the AIR Wheel as a quantitative framework for studying how repeated experience and sensory events organize locomotor states in head-fixed mice.

## Introduction

Locomotion is an experience-dependent behavioral state through which animals interact with changing environments (Clancy et al., 2019; Kay & Frank, 2019). As animals encounter a new context, repeated experience can alter how often they move, the direction in which they move, and how movement is organized across time (Bolivar, 2009; Bolivar et al., 2000; Wood et al., 2018). These experience-dependent changes are important for understanding normal behavioral adaptation and for developing quantitative approaches to study locomotor dysfunction in disease, injury, or with aging (Allen et al., 2004; Montero-Odasso et al., 2017). Although freely moving animals provide the most natural setting for studying locomotion, head-fixed preparations offer a complementary model in which movement can be measured under controlled stimulus conditions while maintaining compatibility with stable physiological recordings, such as electrophysiology, brain imaging, or videography (Bergmann et al., 2022; Carlsen et al., 2022; Chen et al., 2018; Jordan et al., 2021; Paranjape et al., 2026). However, head fixation also constrains the animal’s body and changes the behavioral context in which locomotion occurs. Therefore, it is important to understand how locomotor behavior changes with repeated exposure to the head-fixed environment (Juczewski et al., 2020), how it is shaped by salient movement-inducing stimuli (Inayat, McAllister, Whishaw, et al., 2023), and how it is modulated by cues that predict such stimuli. Defining these forms of experience-dependent locomotor organization in a head-fixed setting is the focus of the present study.

Head-fixed mouse paradigms have been widely used to study behavior under conditions that allow precise stimulus control and stable physiological recordings (Bergmann et al., 2022; Dombeck et al., 2007; Heiney et al., 2014; Takehara et al., 2003; Turner et al., 2023). These paradigms include spherical treadmills, running wheels, linear or motorized treadmills, virtual-reality environments, and reward-based navigation or decision-making tasks, and they have supported major advances in the study of sensory processing, locomotor modulation, motor control, spatial navigation, and learning (Aydin et al., 2018; Dombeck et al., 2007; Harvey et al., 2009; Musall et al., 2019; Niell & Stryker, 2010; Saleem et al., 2013; Vinck et al., 2015). In many of these studies, locomotion is measured because it is essential for interpreting physiological activity or defining behavioral state. However, locomotion itself is often not the main behavior being studied across repeated experience. In addition, many head-fixed locomotor paradigms require prolonged shaping, reward scheduling, or deprivation-based motivation before stable performance emerges. Other approaches, such as motorized treadmills (Abramson et al., 2023; Kraus et al., 2013), provide strong experimental control over locomotor timing but impose movement externally, which differs from paradigms in which animals generate movement in response to defined stimuli. Salient somatosensory stimuli, such as air streams, provide another route for inducing locomotor or state transitions in head-fixed animals because they can evoke movement rapidly while still allowing the animal to generate its own locomotor output (Inayat et al., 2026; Inayat, McAllister, Chang, et al., 2023; Inayat, McAllister, Whishaw, et al., 2023; Paranjape et al., 2026). Yet several questions remain unresolved. How does locomotion change with repeated exposure to the head-fixed environment itself? How do salient movement-inducing stimuli organize transitions between stationary and locomotor states? And how do cues paired with such stimuli modulate locomotion before stimulus onset? Addressing these questions requires a framework in which spontaneous locomotion, stimulus-evoked locomotion, and cue-associated locomotor modulation can be quantified within the same head-fixed behavioral preparation.

In this study, we addressed these questions using a non-motorized wheel-based head-fixed locomotion paradigm in which mice generated their own wheel movement while locomotion was continuously measured with a rotary encoder. Animals progressed through three sequential behavioral phases: repeated wheel exposure, air training, and tone-air training. During repeated wheel exposure, mice were placed on the wheel without air or tone stimulation to characterize spontaneous locomotion and its reorganization across experience. During air training, an air stream was delivered to induce locomotion and remained on until the animal completed a predefined running distance, allowing locomotor transitions across air-on and air-off periods to be quantified. During tone-air training, a tone preceded and briefly overlapped with air delivery, allowing locomotor modulation before and during air onset to be examined. Across these phases, we quantified locomotor engagement, movement direction, and movement magnitude and used multiscale linear mixed-effects analyses to determine how repeated exposure, stimulus delivery, and cue timing organized locomotor behavior in head-fixed mice (Fig. 1).

**Figure 1.**
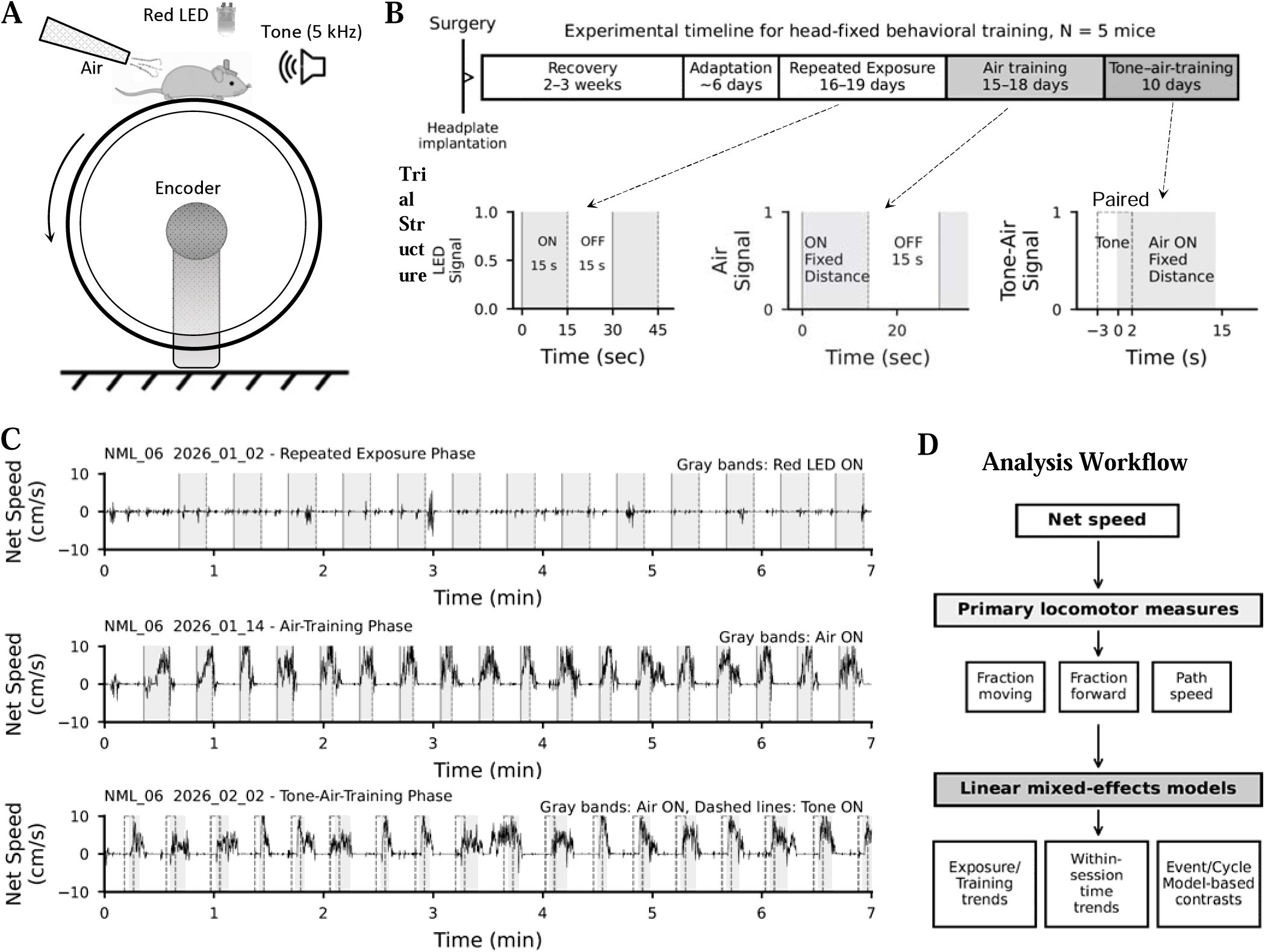
Overview of the apparatus, behavioral paradigm, raw data, and analysis workflow. **A.** Schematic of the head-fixed wheel setup. Mice were head-fixed on a freely rotating wheel while locomotion was measured from the wheel encoder. Air and tone stimuli were delivered during the relevant training phases. **B.** Experimental timeline and trial structure. Following headplate implantation and recovery, mice underwent repeated wheel exposure, air training, and tone-air training. During repeated exposure, red LED-on and LED-off periods alternated in 15-s intervals. During air training, air remained on until the animal reached the programmed distance criterion for that trial, followed by a 15-s air-off interval. During tone-air training, a 5-kHz tone began 3 s before air onset and continued until 2 s after air onset; air remained on until the programmed distance criterion was reached. **C.** Representative encoder-derived signed wheel-speed traces, or net speed, from one mouse across the three behavioral phases. Gray bands indicate red LED-on periods during repeated exposure and air-on periods during air and tone-air training; dashed lines indicate tone onset during tone-air training. Positive and negative values indicate forward and backward wheel movement, respectively. **D.** Analysis workflow. Net speed was used to compute fraction moving, fraction forward, and path speed, which were analyzed across whole-session, within-session, event-aligned, and cycle-epoch scales using linear mixed-effects models.

## Method

### Animals

Five adult male C57BL/6 mice used in this study were obtained from The Jackson Laboratory and housed under standard laboratory conditions at the University of Nevada, Las Vegas animal facility. At the conclusion of the study, mice were euthanized using carbon dioxide (CO□) inhalation followed by cervical dislocation, in accordance with protocols approved by the Institutional Animal Care and Use Committee (IACUC) of the University of Nevada, Las Vegas, and conducted in compliance with the guidelines for the ethical use of animals established by the National Institutes of Health and relevant institutional regulations. CO was delivered from a compressed gas cylinder at a controlled displacement rate of approximately 3.4 L/min, with room air present at the start of exposure. Gas flow was maintained until loss of consciousness and continued for at least 1–2 minutes following cessation of respiration. Cervical dislocation was subsequently performed by trained personnel as a secondary physical method to ensure death.

### Housing and husbandry

Animals were housed in a temperature- and humidity-controlled facility under a standard 12 h light/12 h dark cycle with ad libitum access to food and water. Mice were housed in standard laboratory cages in accordance with institutional guidelines. Animals were monitored daily following surgery and during behavioral training for general health, body condition, and signs of distress. No unexpected adverse events occurred. Humane endpoints were defined in accordance with institutional guidelines and included signs of persistent distress, significant weight loss, or impaired mobility; none were reached.

### Surgery

The procedure was carried out using sterile technique. Animals received a subcutaneous injection of 0.2 mL of a sterile 0.9% saline solution before surgery. Anesthesia was induced and maintained with isoflurane (2–3% for induction; 1–1.5% for maintenance), and the animal was placed on a heating pad. Following induction of anesthesia, the mouse was head-fixed in a stereotaxic apparatus (Harvard Apparatus, Inc). A midline incision was made to expose the skull. The skull surface was cleaned and dried, and a custom-designed headplate was positioned and secured to the skull using dental cement (C&B METABOND®). The headplate was fabricated from black polylactic acid (PLA) material (Official Creality Hyper PLA Filament 1.75mm) using a 3D printer (Creality K1C 3D) and designed to provide stable and repeatable head fixation during behavioral experiments. After implantation, the skin surrounding the headplate was sealed using dental acrylic as needed. Postoperative care included subcutaneous administration of meloxicam (5 mg/kg) for analgesia for 2–3 days following surgery. Animals were allowed to recover fully for about 2-3 weeks before habituation to head fixation and subsequent behavioral testing.

### Behavioral Setup

As described previously, the behavioral apparatus was a custom transparent wheel-based platform for head-fixed mice that permitted simultaneous wheel-encoder recording and multi-view videography (Paranjape et al., 2026). The setup consisted of a rigid aluminum base plate and vertical support rod supporting the transparent running wheel, head-fixation assembly, camera mounts, and air-delivery components. The non-motorized wheel allowed animals to generate their own locomotor output, while a rotary encoder measured wheel rotation, position, and speed.

The system included Arduino-based behavioral control, a National Instruments data-acquisition device for high-resolution recording of encoder and stimulus-control signals, and Raspberry Pi cameras for multi-view video acquisition. Encoder signals were routed to both the Arduino and data-acquisition device, enabling real-time distance-based control of air delivery and offline reconstruction of wheel speed. Air was delivered through a solenoid-controlled syringe-based nozzle directed toward the animal’s lower back. Videos were recorded under infrared illumination, and a visible red LED placed within each camera field of view provided a marker of behavioral-event timing for videos. The present analyses were restricted to wheel-encoder measures.

### Behavioral Paradigm

Behavioral recordings were performed using the transparent wheel-based head-fixed locomotion platform and air-induced running paradigm described previously (Paranjape et al., 2026). Before the analyzed behavioral phases, animals underwent an approximately 6-day adaptation procedure to familiarize them with the apparatus. Mice were initially placed on the transparent wheel without head fixation and allowed to explore and locomote voluntarily. They were then gradually introduced to head fixation while remaining on the wheel, with session durations beginning at approximately 5 min and progressively increasing to approximately 15 min across 3 days. Training and testing were conducted in a dark environment under infrared illumination, and the wheel surface was cleaned between animals and sessions.

Following adaptation, mice progressed through three sequential behavioral phases: 16-19 repeated-exposure sessions, 15-18 air-training sessions, and 10 tone-air-training sessions (Fig. 1B). During repeated wheel exposure, mice were head-fixed on the non-motorized wheel without air-stream stimulation or tone presentation. These sessions were used to further acclimate the animals to head fixation and the behavioral apparatus and to characterize spontaneous wheel movement across repeated experience. Sessions typically lasted approximately 20-25 min, except for one session that lasted approximately 40 min. To provide comparable temporal coverage across sessions, within-session analyses were restricted to the first 20 min. Red LED-on and LED-off periods alternated at 15-s intervals to provide timing markers for video synchronization and regularly spaced temporal anchors for behavioral sampling. These LED-defined events were not treated as air or tone trials, and their possible effects on locomotion were evaluated separately.

Following repeated wheel exposure, animals entered the air-training phase. A mild, continuous air stream directed toward the lower back was used as a movement-inducing stimulus. Air was supplied through the building compressed-air line, regulated through a pressure regulator, and controlled by an Arduino-operated solenoid valve. Because the wheel was non-motorized, all locomotion was generated by the animal. On each trial, air onset initiated the air-on period, and the air stream remained on until the animal reached the programmed distance criterion for that trial, as measured by the rotary encoder.

The distance criterion followed a progressive shaping schedule and varied across sessions and, in some sessions, across trials. Air-training sessions began with programmed criteria ranging from approximately 5 to 20 cm, which were increased in increments of 1.25 or 2.5 cm toward upper criteria ranging from 25 to 55 cm. These values describe the programmed shaping schedule; the actual distance achieved and the duration of air delivery could vary across trials depending on the animal’s performance. Once the assigned distance criterion was reached, the air stream was automatically terminated, marking the beginning of a 15-s air-off interval before the next trial. Air-training sessions lasted approximately 20 min. This phase allowed locomotor behavior to be examined during pre-air baseline, air-induced locomotion, and post-air recovery across the complete progressive training sequence. All recorded shaping and training sessions were included in the longitudinal air-training analyses.

During tone-air training, a 5-kHz tone preceded and briefly overlapped with air delivery. On each trial, the tone was presented alone for 3 s, after which air delivery began while the tone remained on. Following a 2-s tone-air overlap, the tone was terminated, whereas the air stream remained on until the animal reached the programmed distance criterion for that trial. The programmed criteria began at approximately 15 to 20 cm and increased in increments of 1.25 or 2.5 cm toward an upper criterion of 55 cm. As during air training, actual achieved distance and air-on duration could vary according to the animal’s performance. Air offset marked the end of the trial and was followed by a 15-s air-off interval. Tone-air-training sessions lasted approximately 20 min. This phase allowed locomotor behavior to be examined during pre-tone baseline, tone-alone, tone-air overlap, air-only, and post-air periods. Across all phases, signed wheel speed was used to distinguish forward and backward wheel movement, whereas path speed quantified movement magnitude independent of direction. These encoder-derived signals were used to calculate the primary locomotor outcomes described in the Data Analysis subsection.

### Experimental Design

This study used a longitudinal within-subject design in which all five mice progressed through repeated wheel exposure, air training, and tone-air training in a fixed sequence. The design was intended to characterize changes in locomotor behavior across repeated experience and behavioral phases within the same animals.

### Data Analysis

Behavioral and stimulus-timing signals were processed using custom Python scripts in Python version 3.12.9. Wheel-encoder signals acquired through the data-acquisition system were used to derive wheel position, distance traveled, signed wheel speed, and path speed. Event timing was determined from the recorded control signals and verified in the video recordings using a visible LED timing marker. LED intensity was extracted from the camera field of view to identify event onset and offset times. Because the cameras were acquired independently and their effective frame rates varied across sessions, LED-based event timing was used to align video and behavioral signals rather than relying on nominal camera frame rates.

#### Locomotor measures

Encoder-derived measures were used to quantify locomotor engagement, movement direction, and movement magnitude. Wheel displacement was converted to signed wheel speed, with positive values indicating forward wheel movement and negative values indicating backward wheel movement. A threshold of 0.5 cm/s was used to classify locomotor state. Fraction moving was defined as the proportion of time within a session or analysis window during which the absolute signed wheel speed exceeded 0.5 cm/s. Time points with signed wheel speed between −0.5 and 0.5 cm/s were classified as stationary. Forward locomotor fraction was defined as the proportion of time during which signed wheel speed exceeded 0.5 cm/s in the forward direction. Backward movement was correspondingly defined as signed wheel speed below −0.5 cm/s, although backward locomotor fraction was not included as a primary outcome. Path speed was calculated as the absolute value of signed wheel speed and was used to quantify movement magnitude independent of direction. Unless otherwise stated, “speed” refers to path speed throughout the Results.

#### Epoch definitions around event anchors and event-locked locomotor analysis

For event-aligned analyses, locomotor measures were calculated within fixed temporal windows aligned to behavioral or task-related anchor events. Anchor events were defined separately for repeated wheel exposure, air training, and tone-air training.

During repeated wheel exposure, no air or tone stimulus was delivered. Red LED onset, LED-on midpoint, LED offset, and LED-off midpoint were used as regularly spaced virtual-trial anchors for sampling spontaneous locomotion across the session. These anchors provided a temporal structure for behavioral sampling but were not interpreted as air- or tone-stimulus trials.

During air training, anchors were defined from the air-delivery signal. Air onset marked the transition into the air-on period, and air offset marked the transition into the air-off period. The air-on midpoint sampled locomotion during ongoing air delivery, whereas the air-off midpoint sampled locomotion during the interval between air offset and the next air onset. These intermediate anchors allowed rapid changes at air onset and offset to be distinguished from locomotor activity during sustained air-on and air-off periods. Because air termination depended on completion of the programmed distance criterion, the duration of the air-on period and the timing of its midpoint varied across trials.

During tone-air training, anchors were defined relative to the cue-air sequence. Tone onset occurred 3 s before air onset and marked the beginning of the tone-alone period. Air onset occurred while the tone remained on, tone offset occurred 2 s after air onset, and air offset occurred when the animal reached the programmed distance criterion for that trial. Air-on and air-off midpoint anchors were defined as in the air-training phase. Together, these anchors divided the tone-air cycle into ordered epochs representing locomotor behavior before and after tone onset, before and after air onset, around tone offset, during ongoing air delivery, and following air offset.

For each anchor, fixed 1-s pre-anchor and 1-s post-anchor windows were extracted. Fraction moving, forward locomotor fraction, and path speed were calculated separately within each window. Windows were retained only when the complete pre- and post-anchor intervals were available and did not overlap with windows surrounding adjacent anchors. This prevented incomplete sampling and double-counting of the same behavioral observations.

For within-session analyses during repeated wheel exposure, sampled windows were restricted to the first 20 min of each session to provide comparable temporal coverage across animals and sessions. One recording extended beyond this duration, and windows occurring after 20 min were not included in the within-session analysis. To test for locomotor anticipation before the next air trial, locomotor measures following the air-off midpoint were additionally compared with those in the next cycle’s pre-air-on window.

### Inclusion and exclusion criteria

No a priori animal-level exclusion criteria were applied, and all five animals were retained in the study. Recorded shaping and training sessions were not excluded on the basis of behavioral performance.

Event-aligned windows were included only when the complete analysis interval was available and did not overlap with adjacent anchor-defined windows. For within-session analyses during repeated wheel exposure, observations were restricted to the first 20 min of each session, as described above. No additional performance-based exclusions were applied.

### Statistical Analysis

Statistical analyses were designed to account for the longitudinal, repeated-measures, and partially unbalanced structure of the dataset. Animals contributed unequal numbers of sessions, behavioral cycles, and valid epoch windows across phases. Linear mixed-effects models were therefore used as the primary inferential framework because they accommodate repeated observations and unequal numbers of measurements. Separate models were fitted for fraction moving, forward locomotor fraction, and path speed.

#### Linear mixed-effects modeling

Models were fitted to observed session-level or epoch-window values, depending on the analysis. Session-level models were used to examine whole-session changes across repeated wheel exposure, with each animal-session contributing one observation per outcome. Epoch-level models were used to examine within-session patterns and event-aligned locomotor dynamics around LED-defined events, air-cycle events, and tone-air-cycle events.

Continuous predictors, including exposure or training session and within-session time, were mean-centered before model fitting. Within-session time was scaled in 10-min units so that its coefficient represented the expected change in the outcome per 10-min increase within a session (session_time_10m_c). When interactions were examined at early and late exposure or training levels, these levels were defined as the 10th and 90th percentiles of the corresponding session variable, with the mean representing the centered reference level.

Random intercepts were included to account for repeated observations from the same animal and, where applicable, the same animal-day/session, behavioral cycle, or event anchor. Type III tests of fixed effects were used where appropriate to evaluate interactions before performing follow-up contrasts or simple-trend analyses. The exact model formulas and random-effects structures are reported with the corresponding analyses in the Results.

#### Model-based contrasts and marginal trends

For event-aligned analyses, model-based contrasts were used to test task-relevant transitions within each behavioral sequence. Planned contrasts were defined from the experimental event structure and primarily compared adjacent epochs. Air-onset and tone-onset effects, for example, were calculated as the model-estimated difference between the post-event and pre-event windows. Positive estimates indicate an increase in the locomotor outcome across the transition, whereas negative estimates indicate a decrease.

For air-training and tone-air-training analyses, the same fitted epoch-level model for each outcome was used to obtain two complementary summaries. Planned adjacent contrasts characterized transitions across the behavioral cycle, whereas epoch-specific marginal trends characterized changes across training sessions or within-session time. Training-session trends were estimated while holding within-session time at its mean, and within-session-time trends were estimated while holding training session at its mean.

Where multiple planned contrasts or marginal trends were displayed for the same outcome, p values were adjusted using the Holm procedure within the corresponding contrast or trend family. Follow-up contrasts evaluated at early, mean, and late exposure levels were similarly Holm-corrected across the displayed exposure levels within each outcome.

#### Statistical reporting

Satterthwaite approximations were used to calculate degrees of freedom for fixed-effect tests, planned contrasts, and marginal-trend estimates. Results are reported as regression coefficients or contrast estimates (β), standard errors, t or F statistics with the corresponding degrees of freedom, and p values. Statistical significance was assessed at p < 0.05, and 95% confidence intervals were used for graphical summaries. Marginal and conditional R² values were calculated where appropriate to summarize the variance explained by fixed effects alone and by the combined fixed and random effects, respectively.

#### Statistical tools

All analyses were performed in R version 4.3.3. Linear mixed-effects models were fitted using the lmer() function from the lme4 package (version 1.1-37). The lmerTest package (version 3.1-3) was used to obtain Type III fixed-effect tests, p values, and Satterthwaite approximations of degrees of freedom. Estimated marginal means and planned contrasts were obtained using the emmeans() function, and epoch-specific training-session and within-session-time trends were estimated using the emtrends() function from the emmeans package. Holm adjustments were applied within the specified families of contrasts or trend estimates. Marginal and conditional R^2^ values for the linear mixed-effects models were calculated using the r2() function from the “performance” package according to the method of Nakagawa et al. (Nakagawa et al., 2017). Marginal R^2^ represents the variance explained by the fixed effects, whereas conditional R^2^ represents the variance explained by the combined fixed and random effects.

## Results

The results are organized around the three sequential behavioral phases (repeated exposure, air training, and tone-air training) which the head-fixed mice experienced on the wheel setup (Fig. 1A and 1B). Across all phases, locomotor behavior was quantified from encoder-derived signed wheel speed, also referred to as net speed, in which positive and negative values indicate opposite directions of wheel rotation (Fig. 1C). From this signed speed signal, we derived three primary locomotor measures: fraction moving, forward locomotor fraction, and path speed corresponding to the quantification of locomotor engagement, movement direction, and movement magnitude independent of direction. Using linear mixed-effects models, these measures were analyzed at multiple temporal scales, including whole-session behavior, within-session dynamics, and event-aligned epoch windows, to determine how repeated exposure and training shaped locomotor organization (Fig. 1D).

### Repeated head-fixed wheel exposure increased spontaneous locomotor engagement, forward-directed movement, and speed

We first examined whether repeated experience of the wheel environment altered locomotor state occupancy, direction, and magnitude during the repeated exposure phase. For this analysis, whole-session locomotor measures were used. For each of the locomotor measures (fraction moving, fraction forward, and speed), we fit a linear mixed-effects model with exposure session as a fixed effect and animal as a random intercept [outcome ∼ exposure_session + (1 | animal)]. Measures were obtained from 5 animals across 86 repeated exposure sessions, with 16–19 sessions per animal. At the whole-session level, animals became progressively more locomotor-active across exposure sessions as there was a significant increase in all the locomotor measures; fraction moving [β = 0.020 per session, SE = 0.003, t(81.1) = 6.97, p < 0.001], fraction forward [β = 0.022 per session, SE = 0.003, t(81.1) = 7.52, p < 0.001] and speed [β = 0.264 cm/s per session, SE = 0.042, t(81.2) = 6.26, p < 0.001] (Fig. 2A). Visual inspection of individual animal trajectories indicated that one animal showed a particularly large increase across repeated exposure sessions (Fig. 2A). To determine whether the effects were driven by any single animal, we performed a leave-one-animal-out sensitivity analysis. The whole-session exposure-session model was refit five times for each outcome, each time excluding one animal. The exposure-session effect remained positive and significant in every leave-one-out model. For fraction moving, β estimates ranged from 0.0069 to 0.0244 per session across leave-one-out models, with all p values < 0.001. For forward locomotor fraction, β estimates ranged from 0.0086 to 0.0266 per session, with all p values < 0.001. For speed, β estimates ranged from 0.054 to 0.341 cm/s per session, with all p values < 0.001. Together, these whole-session measures indicate that repeated head-fixed wheel exposure increased locomotor engagement, shifted spontaneous behavior toward forward movement, and increased running speed across repeated exposure.

**Figure 2.**
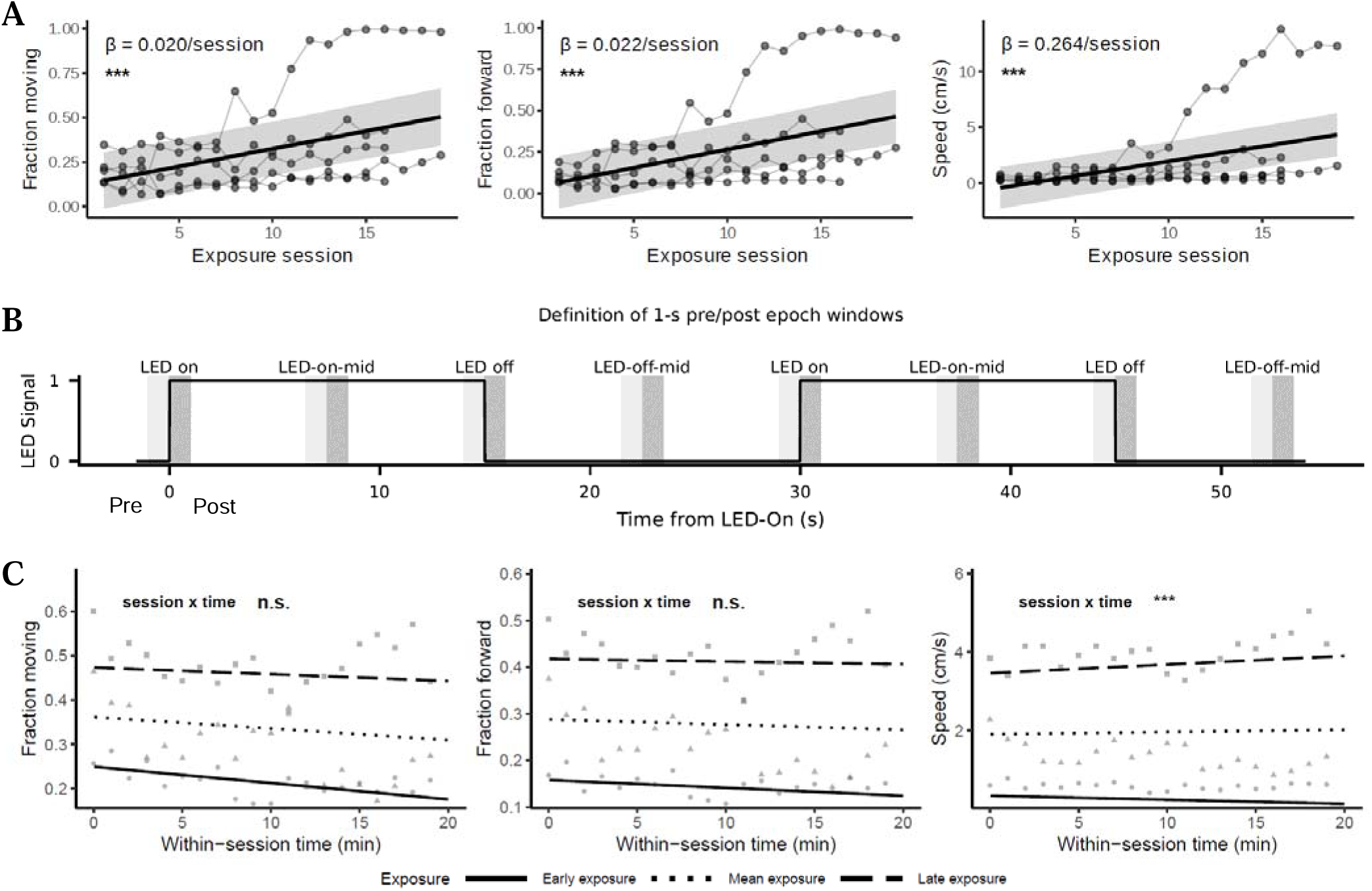
Repeated exposure shapes spontaneous locomotion in head-fixed mice. **A.** Whole-session locomotor measures were analyzed during the repeated head-fixed wheel-exposure phase. Fraction moving, fraction forward, and speed are plotted across exposure sessions. Gray points and connecting lines show individual animal-session values, and the black line with gray shading shows the linear mixed-effects model fit with 95% confidence interval. Across repeated exposure, mice showed increased locomotor engagement, increased forward-directed locomotion, and increased speed. **B.** Definition of the LED-defined 1-s pre/post epoch windows used for within-session sampling. During repeated wheel exposure, LED timing events provided a regularly spaced timing structure for sampling spontaneous locomotion. Within each virtual cycle, 1-s windows were defined around LED on, LED-on midpoint, LED off, and LED-off midpoint. **C.** Within-session locomotor dynamics were examined using sampled 1-s epoch pre-windows from the first 20 min of each repeated-exposure session. Points show binned epoch-level summaries, calculated as mean locomotor values within within-session time bins, and lines show model-predicted trajectories across within-session time at early, mean, and late exposure levels. These exposure levels correspond to model-estimated values at the 10th percentile, mean, and 90th percentile of exposure session. *** p < 0.001.

### Repeated exposure reorganized within-session locomotor dynamics across sessions

To investigate variations in locomotion within each session and whether within-session patterns changed across repeated exposure sessions, we sampled locomotor measures at regular intervals across session time. These intervals were defined by LED timing events (Fig. 1C, top panel), which provided a regularly spaced structure for sampling spontaneous locomotion during repeated head-fixed wheel exposure. Within each virtual cycle, four anchor points were defined: LED on, LED-on midpoint, LED off, and LED-off midpoint (Fig. 2B). For the within-session trend analysis, a single 1-s pre-anchor window was used as the sampled estimate of locomotor state and speed at each anchor point. To ensure comparable temporal coverage across animals and sessions, sampled windows were restricted to the first 20 min of each repeated exposure session. This analysis included the same 5 animals and 84 repeated exposure sessions, with 11,546 sampled windows. Linear mixed-effects models included exposure session, within-session time, and their interaction as fixed effects, with random intercepts for animal and animal-day/session [outcome ∼ exposure_session_c × session_time_10m_c + (1 | animal) + (1 | animal_day)].

Consistent with the whole-session analysis, sampled-window analyses showed that, at the mean within-session time, fraction moving increased across exposure sessions [β = 0.019 per session, SE = 0.003, t(74.2) = 6.64, p < 0.001], as did forward locomotor fraction [β = 0.021 per session, SE = 0.003, t(76.4) = 7.05, p < 0.001] and speed [β = 0.266 cm/s per session, SE = 0.043, t(78.6) = 6.23, p < 0.001]. Within individual sessions, locomotor state occupancy declined later in the session. At the mean exposure session, fraction moving decreased across within-session time [β = −0.026 per 10 min, SE = 0.005, t(11472.7) = −4.81, p < 0.001] as well as forward locomotor fraction [β = −0.011 per 10 min, SE = 0.005, t(11471.2) = −2.43, p = 0.015] (Fig. 2C left and middle panels). The exposure session × within-session time interaction was not significant for fraction moving or forward locomotor fraction (both p > 0.05), indicating that the within-session decline in locomotor state occupancy was relatively stable across repeated exposure sessions.

Speed showed a clearer reorganization across within-session time. At the mean exposure session, speed showed a positive but non-significant trend across within-session time (p > 0.05). However, the exposure session × within-session time interaction was significant [β = 0.025 cm/s per session per 10 min, SE = 0.006, t(11467.1) = 3.92, p < 0.001], indicating that the within-session speed profile changed across repeated exposure (Fig. 2C right panel). Simple-slope analyses clarified this interaction. At early exposure, defined as the 10th percentile of exposure session, speed decreased across within-session time [β = −0.104 cm/s per 10 min, SE = 0.052, t(11468.9) = −1.99, p = 0.047]. At late exposure, defined as the 90th percentile of exposure session, speed increased across within-session time [β = 0.220 cm/s per 10 min, SE = 0.051, t(11463.9) = 4.29, p < 0.001]. Thus, repeated head-fixed wheel exposure increased overall locomotor activity across days and altered how movement magnitude unfolded within individual sessions.

### LED onset modulated spontaneous locomotion

To test whether the red LED-defined timing events modulated locomotion during repeated wheel exposure, we analyzed pre-to-post changes around LED-associated anchors (Fig. 2B). As in the previous section, this analysis used the first 20 min of each repeated exposure session and four anchor types were included: LED onset, LED-on midpoint, LED offset, and LED-off midpoint. For each anchor, separate 1s pre-anchor and 1s post-anchor windows were extracted, allowing locomotor measures to be compared immediately before and after each LED-defined event (Fig. 3A-B). The analysis included 11,546 LED-defined anchor events, corresponding to 23,092 pre- or post-anchor windows, from 5 animals and 84 repeated exposure sessions.

**Figure 3.**
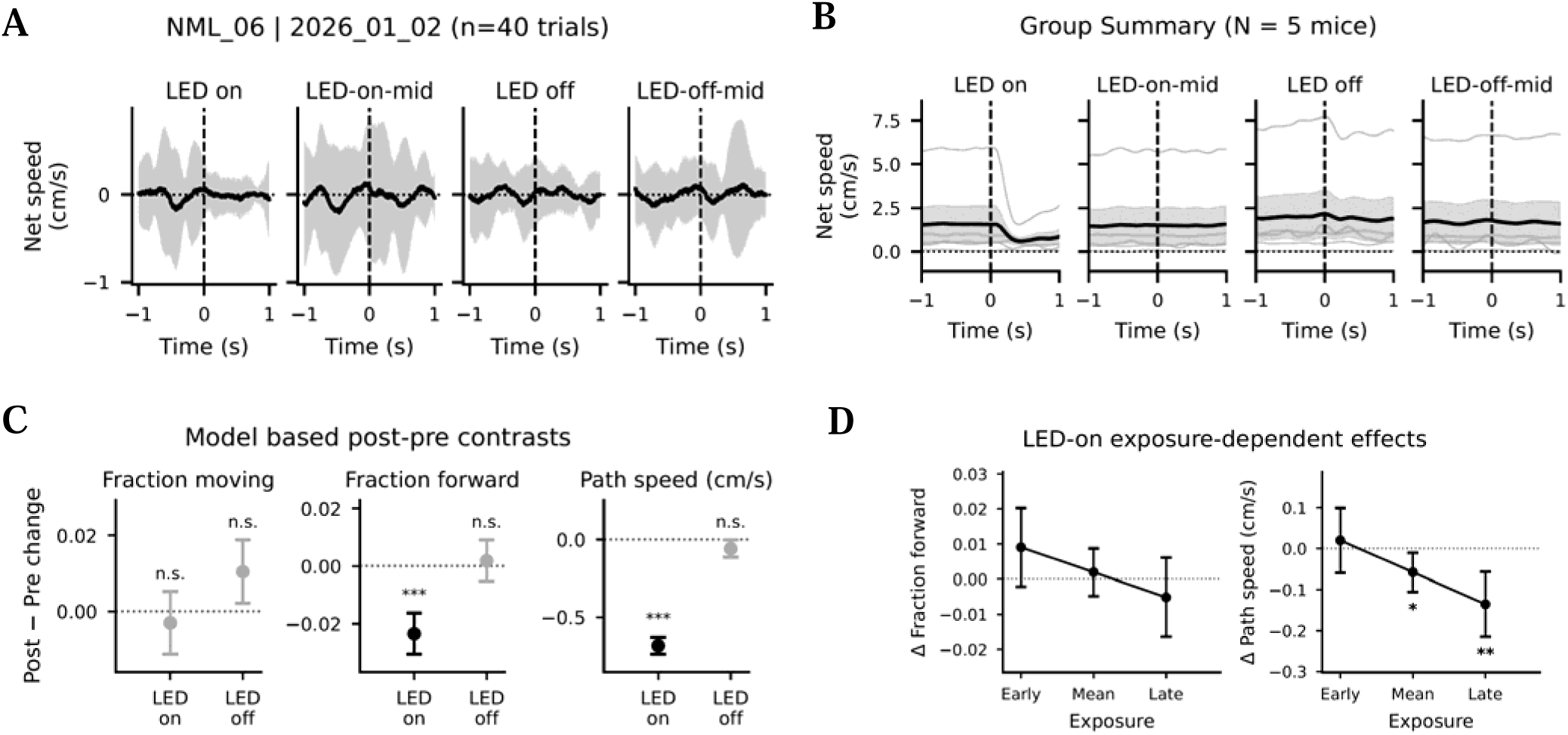
LED modulated spontaneous locomotion. **A.** Representative event-aligned net-speed traces from one mouse/session during the repeated exposure phase. Traces are aligned to LED onset, LED-on midpoint, LED offset, and LED-off midpoint. During this phase, no air stimulus was delivered; LED timing events were used to define virtual trial structure. The black line shows the mean net-speed trace across virtual trials from the representative session, and gray shading shows variability across trials. Dashed vertical lines indicate the aligned LED-defined event time, and dotted horizontal lines indicate zero net speed. The representative session contained 40 virtual trials. **B.** Group-level event-aligned net-speed traces across animals. Thin gray lines show individual animal means, the black line shows the group mean, and gray shading shows the standard error of mean. **C.** Model-based post-minus-pre contrasts for the primary locomotor measures at LED onset and LED offset. Points show estimated post-minus-pre changes and vertical bars show 95% confidence intervals. LED onset was associated with reduced fraction forward and reduced path speed. **D.** Exposure-dependent LED-on effects for fraction forward and path speed. Points show model-estimated post-minus-pre changes at early, mean, and late exposure levels, estimated at mean within-session time. LED-on-associated modulation became progressively more negative across repeated exposure, indicating stronger reductions in forward locomotor fraction and path speed after LED onset. In C and D, black points indicate significant effects and gray points indicate non-significant effects. Dotted horizontal lines indicate zero change. Significance labels are based on Holm-corrected p-values within each outcome. * p < 0.05, ** p < 0.01, *** p < 0.001.

For each locomotor measure, a linear mixed-effects model was fit with anchor identity, window position, exposure session, and within-session time as fixed effects, with random intercepts for animal, animal-day/session, virtual cycle, and event-anchor identity [outcome ∼ anchor_name × window_position + exposure_session_c + session_time_10m_c + (1 | animal) + (1 | animal_day) + (1 | event_id) + (1 | event_anchor_id)]. In these models, virtual-cycle identity (event_id) accounted for shared variability among anchor samples taken from the same virtual cycle, whereas event-anchor identity paired the pre- and post-window observations from the same anchor event, allowing post-minus-pre changes to be estimated while accounting for the non-independence of the two windows. After running these models, Type III tests of fixed effects revealed significant anchor_name × window_position interactions for forward locomotor fraction [F(3, 11546.0) = 12.08, p < 0.001] and path speed [F(3, 11546.0) = 149.26, p < 0.001], but not for fraction moving. Thus, LED-defined timing events significantly modulated the direction and magnitude of locomotion, but did not robustly modulate the overall probability of movement. Model-based post-minus-pre contrasts were then used to identify which LED-defined transitions contributed to these effects. LED onset was associated with a decrease in forward locomotor fraction [β = −0.023, SE = 0.004, t(11546.0) = −6.49, Holm-corrected p < 0.001] and a decrease in path speed [β = −0.684 cm/s, SE = 0.028, t(11546.0) = −24.81, Holm-corrected p < 0.001] (Fig. 3C). In contrast, fraction moving did not change significantly after LED onset (p > 0.05). LED offset and midpoint anchors were not associated with significant Holm-corrected post-minus-pre changes in fraction moving, forward locomotor fraction, or path speed. Together, these results indicate that the strongest LED-associated modulation was aligned to LED onset and was expressed primarily as a reduction in forward-directed locomotion and movement speed, rather than as a simple reduction in the probability of movement.

To further investigate whether LED-on-associated pre-to-post modulation changed across repeated exposure or across within-session time, additional LED-on-specific models were fit using window position, exposure session, within-session time, and their interactions as fixed effects, with random intercepts for animal, animal-day/session, and event-anchor identity [outcome ∼ window_position × exposure_session_c × session_time_10m_c + (1 | animal) + (1 | animal_day) + (1 | event_anchor_id)]. These models showed significant window_position × exposure_session interactions, whereas session-time-related interactions involving window position were not significant. Thus, LED-on-associated pre-to-post modulation changed across repeated exposure but did not show clear evidence of changing systematically within individual sessions. Exposure-dependent modulation was evident for forward locomotor fraction [β = −0.0029, SE = 0.0006, t(2921.0) = −4.98, p < 0.001] and path speed [β = −0.100 cm/s/session, SE = 0.005, t(2921.0) = −18.96, p < 0.001] but was weaker for fraction moving [β = −0.0014, SE = 0.0006, t(2921.0) = −2.25, p = 0.025].

As a follow-up analysis, model-estimated post-minus-pre contrasts were evaluated at early, mean, and late exposure levels while holding within-session time at its mean. P-values for these displayed contrasts were Holm-corrected across exposure levels within each outcome. The post-minus-pre estimates became progressively more negative across repeated exposure, indicating that LED-on-associated modulation strengthened with exposure. For path speed, LED onset was associated with a significant decrease at mean exposure [β = −0.058 cm/s, SE = 0.024, Holm-corrected p = 0.035], and this decrease was stronger at late exposure [β = −0.135 cm/s, SE = 0.040, Holm-corrected p = 0.002] (Fig. 3D). Together, these findings indicate that LED-defined timing events were behaviorally non-neutral during repeated wheel exposure, with LED onset producing the clearest exposure-dependent modulation of spontaneous locomotor speed.

### Air delivery structured locomotion across the full air-on and air-off cycle

For the next air-training phase, the structure of locomotor behavior across the full air-on and air-off cycle was examined. For this analysis, each air cycle was represented as an ordered sequence of eight 1-s epoch windows: pre-air-on, post-air-on, pre-air-on-midpoint, post-air-on-midpoint, pre-air-off, post-air-off, pre-air-off-midpoint, and post-air-off-midpoint (Fig. 4A-B). Linear mixed-effects models were fit to the actual window values, with air-cycle epoch, air-training session, within-session time, and their interactions included as fixed effects [outcome ∼ epoch × phase_session_c + epoch × session_time_10m_c + (1 | animal) + (1 | animal_day) + (1 | air_cycle)]. Random intercepts were included for animal, animal-day/session, and air-cycle identity. Model-based adjacent contrasts were then used to test sequential changes across the air cycle at the mean air-training session and mean within-session time. Contrast p-values were corrected across all displayed air-cycle contrasts within each outcome using the Holm method. This analysis included 5 animals, 78 animal-day sessions, 3,532 air cycles, and 28,229 epoch observations.

**Figure 4.**
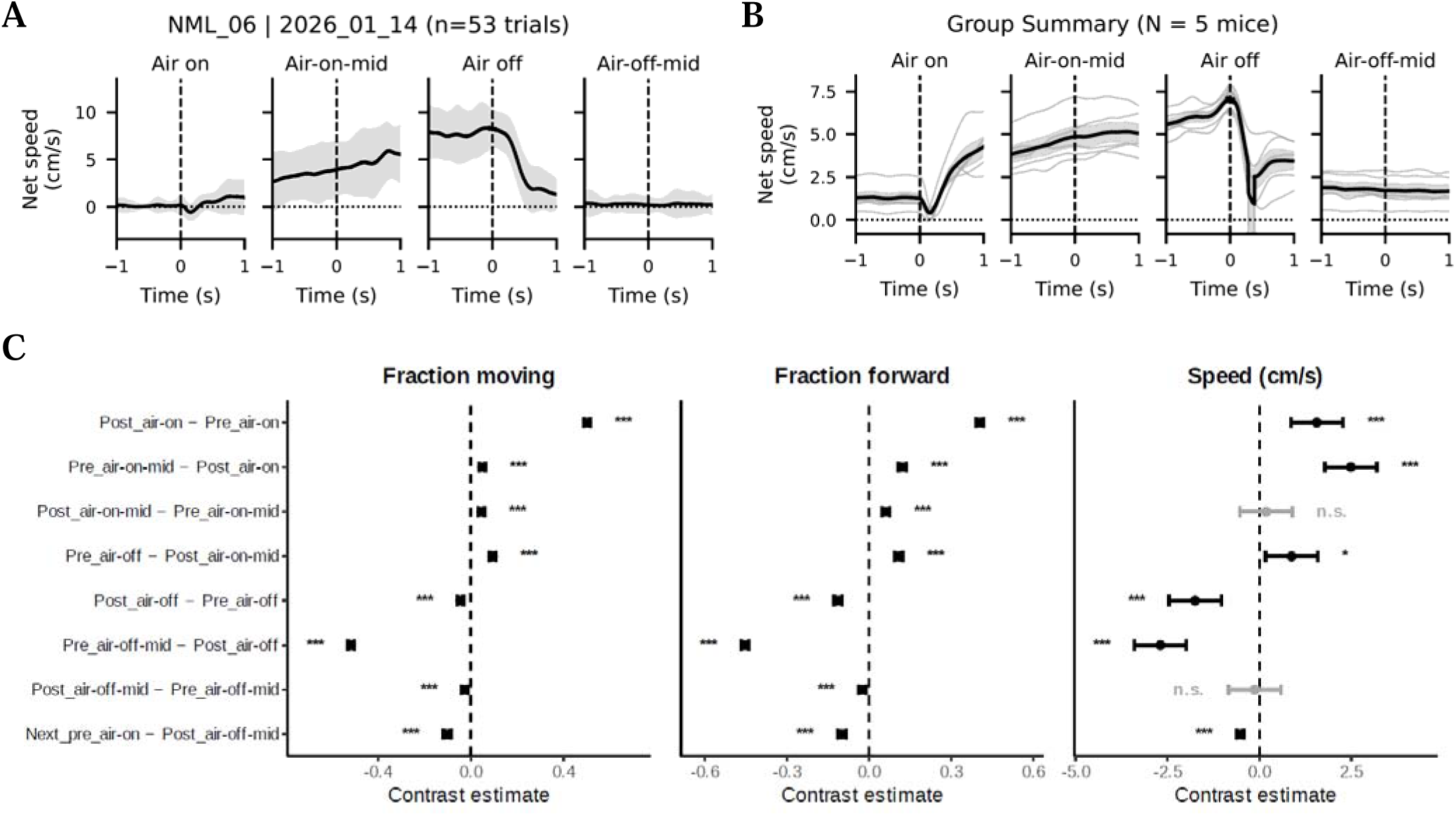
Air delivery structures locomotion across the full air-on and air-off cycle. **A.** Representative event-aligned net-speed traces from one mouse/session during the air-training phase. Traces are aligned to air onset, air-on midpoint, air offset, and air-off midpoint. The black line shows the mean net-speed trace across air cycles from the representative session, and gray shading shows variability across cycles. Dashed vertical lines indicate the aligned event time, and dotted horizontal lines indicate zero net speed. The representative session contained 53 air cycles. **B.** Group-level event-aligned net-speed traces across animals. Thin gray lines show individual animal means, the black line shows the group mean, and gray shading shows standard error around the group mean. **C.** Planned model-based contrasts across the ordered air-on and air-off cycle for fraction moving, fraction forward, and path speed. Contrast estimates were obtained from linear mixed-effects models fit to 1-s epoch windows across the air-training phase. Positive values indicate increases in the locomotor measure across the specified transition, whereas negative values indicate decreases. Points show contrast estimates and horizontal bars show 95% confidence intervals. The dashed vertical line indicates zero change. Black points indicate statistically significant planned contrasts, and gray points indicate non-significant contrasts. All p values were Holm corrected. * p < 0.05, ** p < 0.01, *** p < 0.001.

Air delivery produced a strong temporal organization of locomotor engagement. Fraction moving increased sharply from pre-air-on to post-air-on windows [β = 0.501, SE = 0.007, t(24681.8) = 72.84, Holm-corrected p < 0.001] (Fig. 4C, left panel). It continued to increase across the air-on period, with significant increases from post-air-on to pre-air-on-midpoint [β = 0.049, SE = 0.007, t(24681.5) = 7.09, Holm-corrected p < 0.001], from pre-air-on-midpoint to post-air-on-midpoint [β = 0.045, SE = 0.007, t(24680.5) = 6.59, Holm-corrected p < 0.001], and from post-air-on-midpoint to pre-air-off [β = 0.094, SE = 0.007, t(24680.7) = 13.70, Holm-corrected p < 0.001]. After air offset, fraction moving declined. Fraction moving decreased across air-off event [β = −0.045, SE = 0.007, t(24687.3) = −6.52, Holm-corrected p < 0.001], from post-air-off to pre-air-off-midpoint [β = −0.516, SE = 0.007, t(24685.5) = −74.90, Holm-corrected p < 0.001], and across the air-off midpoint [β = −0.026, SE = 0.007, t(24678.7) = −3.78, Holm-corrected p < 0.001]. Summarizing the cycle, air onset rapidly increased locomotor engagement, locomotion remained elevated and continued to build across the air-on period, and locomotor engagement declined after air offset.

Forward-directed locomotion showed a similar air-cycle organization. Forward locomotor fraction increased across air-on event [β = 0.404, SE = 0.007, t(24683.6) = 56.00, Holm-corrected p < 0.001] and continued to rise across the air-on period, including early air-on progression [β = 0.121, SE = 0.007, t(24683.2) = 16.80, Holm-corrected p < 0.001], the air-on midpoint transition [β = 0.061, SE = 0.007, t(24682.3) = 8.39, Holm-corrected p < 0.001], and late air-on progression toward air offset [β = 0.108, SE = 0.007, t(24682.4) = 15.00, Holm-corrected p < 0.001] (Fig. 4C, middle panel). Following air offset, forward locomotor fraction decreased from pre-air-off to post-air-off [β = −0.114, SE = 0.007, t(24689.2) = −15.80, Holm-corrected p < 0.001], declined strongly from post-air-off to pre-air-off-midpoint [β = −0.453, SE = 0.007, t(24687.4) = −62.80, Holm-corrected p < 0.001], and decreased further across the air-off midpoint [β = −0.025, SE = 0.007, t(24680.4) = −3.41, Holm-corrected p < 0.001]. These results indicate that air delivery did not merely increase movement in general, but organized movement into a strongly forward-directed locomotor state.

Speed followed the same broad air-cycle structure, but with greater variability than the locomotor state measures. Speed increased after air onset [pre-air-on to post-air-on: β = 1.56 cm/s, SE = 0.36, t(24708.0) = 4.31, Holm-corrected p < 0.001] and increased further during early air-on progression [post-air-on to pre-air-on-midpoint: β = 2.49 cm/s, SE = 0.36, t(24707.0) = 6.88, Holm-corrected p < 0.001] (Fig. 4C, right panel). The local air-on midpoint transition was not significant for speed [β = 0.181 cm/s, SE = 0.36, t(24706.0) = 0.50, Holm-corrected p = 1.000], whereas speed increased again during late air-on progression toward air offset [β = 0.871 cm/s, SE = 0.36, t(24706.0) = 2.41, Holm-corrected p = 0.0477]. After air offset, speed decreased from pre-air-off to post-air-off [β = −1.75 cm/s, SE = 0.36, t(24714.0) = −4.84, Holm-corrected p < 0.001] and declined further during early air-off recovery [β = −2.69 cm/s, SE = 0.36, t(24711.0) = −7.44, Holm-corrected p < 0.001]. The later air-off midpoint transition was not significant for speed [β = −0.129 cm/s, SE = 0.36, t(24704.0) = −0.36, Holm-corrected p = 1.000].

We additionally tested whether locomotion increased again before the next air onset by comparing the post-air-off-midpoint window with the next cycle’s pre-air-on window. The next pre-air-on window showed lower fraction moving [β = −0.102, SE = 0.008, t(3459.3) = −12.40, Holm-corrected p < 0.001], lower forward locomotor fraction [β = −0.100, SE = 0.008, t(3459.3) = −12.40, Holm-corrected p < 0.001], and lower speed [β = −0.530 cm/s, SE = 0.050, t(3459.3) = −10.70, Holm-corrected p < 0.001] relative to the post-air-off-midpoint window. Thus, during air training, locomotion continued to return toward a low pre-air baseline rather than increasing before the next air delivery.

The air-cycle model explained a large fraction of variance in locomotor state measures. For fraction moving, the marginal R² was 0.433 and the conditional R² was 0.497. For forward fraction, the marginal R² was 0.389 and the conditional R² was 0.460. In contrast, the speed model had lower explanatory power, with marginal R² = 0.022 and conditional R² = 0.031, indicating the stronger consistency of locomotor state and direction across air-cycle epoch compared to trial-to-trial variation in movement magnitude. Together, these results show that air delivery imposed a robust temporal structure on locomotor behavior: movement and forward locomotion rose rapidly after air onset, remained elevated across the air-on period, and declined after air offset.

### Repeated air training refined air-cycle locomotor organization across sessions and within-session time

We next examined whether locomotor organization across the air-on/air-off cycle changed across repeated air-training sessions and across time within each session. Using the same air-cycle models described above, model-based marginal trends were estimated separately for each epoch. Phase-session trends tested whether each epoch changed across repeated air-training sessions while holding within-session time at its mean. Within-session-time trends tested whether each epoch changed later within individual sessions while holding air-training session at its mean. P-values were Holm-corrected across epoch-specific slopes within each outcome and trend type.

Across air-training sessions, fraction moving decreased during baseline and late air-off epochs, but not during most air-on epochs. Fraction moving decreased across sessions at the pre-air-on epoch [β = −0.021/session, SE = 0.002, t(116.5) = −10.18, Holm-corrected p < 0.001], pre-air-off-midpoint epoch [β = −0.023/session, SE = 0.002, t(116.6) = −11.31, Holm-corrected p < 0.001], and post-air-off-midpoint epoch [β = −0.024/session, SE = 0.002, t(116.6) = −11.84, Holm-corrected p < 0.001] (Fig. 5A, left panel). In contrast, fraction moving did not change significantly across sessions during the following epochs: post-air-on, pre-air-on midpoint, post-air-on midpoint, pre-air-off, and post-air-off (all Holm-corrected p > 0.05). This pattern indicates that repeated air training reduced locomotor engagement during baseline and late air-off periods, whereas locomotor engagement during the air-on portion of the cycle remained relatively stable.

**Figure 5.**
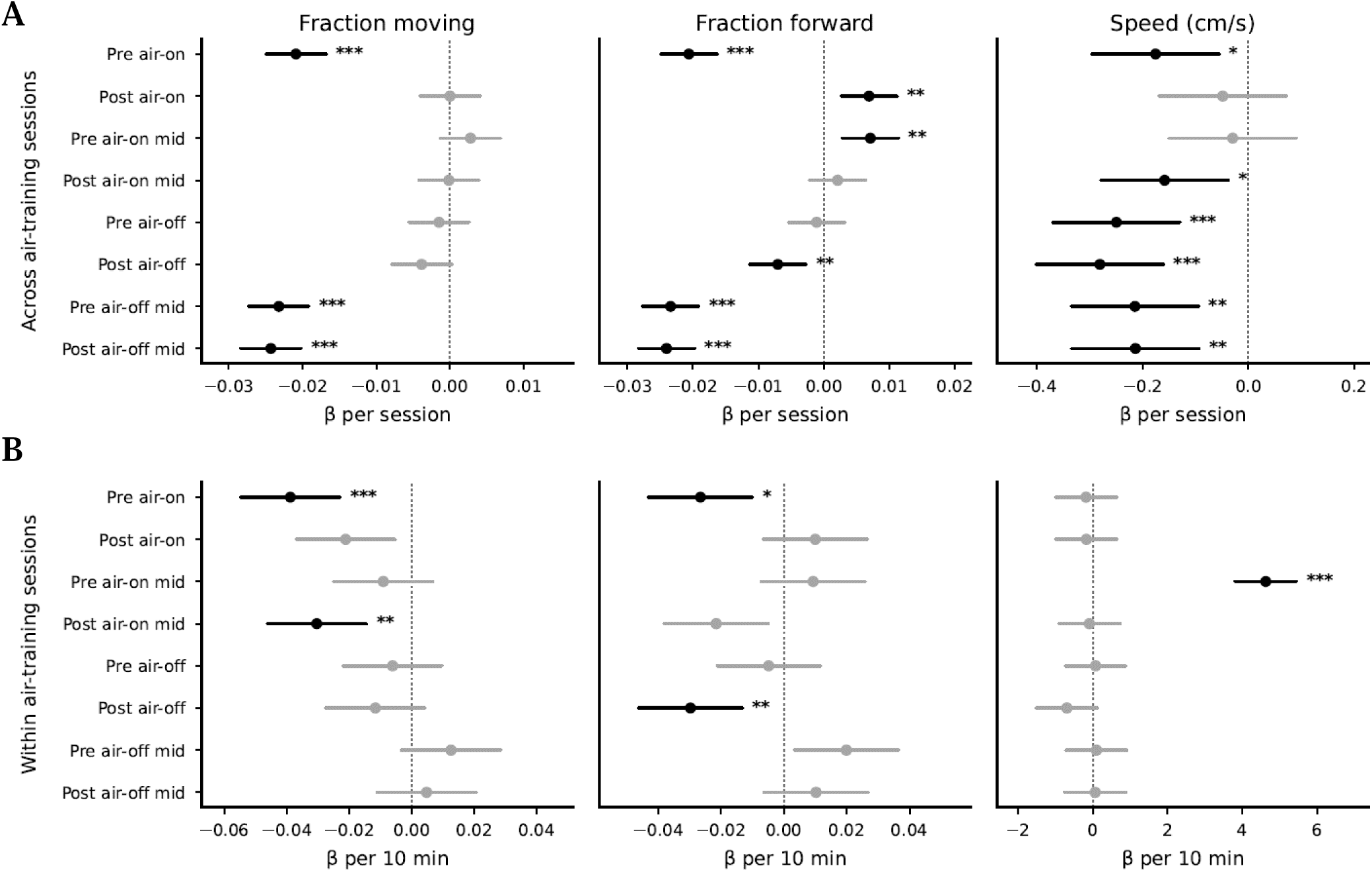
Across and within session changes in locomotion across the full air-on and air-off cycle. **A.** Model-estimated air-training-session trends for each air-cycle epoch during air training. Slopes are shown as β per air-training session and were estimated at mean within-session time. **B.** Model-estimated within-session-time trends for each air-cycle epoch. Slopes are shown as β per 10 min and were estimated at mean air-training session. In A and B, points show model-estimated slopes and horizontal bars show 95% confidence intervals. The dotted vertical line indicates zero change. Negative values indicate decreases across training sessions or later within a session, whereas positive values indicate increases. Black points indicate significant slopes and gray points indicate non-significant slopes. All p values were Holm corrected. * p < 0.05, ** p < 0.01, *** p < 0.001.

Forward locomotor fraction showed a related but more structured training-related pattern. Forward fraction decreased across sessions during pre-air-on [β = −0.021/session, SE = 0.002, t(115.3) = −9.56, Holm-corrected p < 0.001], post-air-off [β = −0.007/session, SE = 0.002, t(115.3) = −3.26, Holm-corrected p = 0.0065], pre-air-off midpoint [β = −0.023/session, SE = 0.002, t(115.4) = −10.86, Holm-corrected p < 0.001], and post-air-off midpoint [β = −0.024/session, SE = 0.002, t(115.4) = −11.14, Holm-corrected p < 0.001] (Fig. 5A, middle panel). In contrast, forward fraction increased across sessions during early air-on epochs, including post-air-on [β = 0.0069/session, SE = 0.002, t(115.2) = 3.20, Holm-corrected p = 0.0065] and pre-air-on midpoint [β = 0.0071/session, SE = 0.002, t(115.2) = 3.29, Holm-corrected p = 0.0065] and did not change significantly at post-air-on midpoint or pre-air-off (Holm-corrected p > 0.05). Thus, repeated air training reduced forward-directed movement during baseline and air-off periods while selectively preserving or enhancing forward-directed locomotion during early air-on periods.

Speed showed a broader decrease across sessions, particularly outside the early air-on period. Speed decreased across sessions at pre-air-on [β = −0.176 cm/s/session, SE = 0.061, t(619.9) = −2.88, Holm-corrected p = 0.0167], post-air-on midpoint [β = −0.159 cm/s/session, SE = 0.061, t(618.6) = −2.60, Holm-corrected p = 0.0290], pre-air-off [β = −0.250 cm/s/session, SE = 0.061, t(618.0) = −4.09, Holm-corrected p < 0.001], post-air-off [β = −0.281 cm/s/session, SE = 0.061, t(619.4) = −4.59, Holm-corrected p < 0.001], pre-air-off midpoint [β = −0.215 cm/s/session, SE = 0.061, t(620.8) = −3.51, Holm-corrected p = 0.0029], and post-air-off midpoint [β = −0.214 cm/s/session, SE = 0.061, t(620.8) = −3.50, Holm-corrected p = 0.0029] (Fig. 5A, right panel). In contrast, speed did not change significantly across sessions at post-air-on or pre-air-on midpoint (Holm-corrected p > 0.05). Thus, repeated air training did not simply increase locomotor output globally. Instead, speed declined across baseline, late air-on, and air-off epochs, while early air-on speed was relatively preserved.

Within-session-time trends showed a more selective pattern. Fraction moving decreased later within sessions at pre-air-on [β = −0.039 per 10 min, SE = 0.008, t(27775.4) = −4.81, Holm-corrected p < 0.001] and post-air-on midpoint [β = −0.030 per 10 min, SE = 0.008, t(27764.4) = −3.77, Holm-corrected p = 0.0012] (Fig. 5B, left panel). Other fraction-moving epochs did not show significant within-session trends (all Holm-corrected p > 0.05). Forward locomotor fraction decreased later within sessions at pre-air-on [β = −0.027 per 10 min, SE = 0.008, t(27926.7) = −3.15, Holm-corrected p = 0.0115] and post-air-off [β = −0.030 per 10 min, SE = 0.008, t(27925.1) = −3.54, Holm-corrected p = 0.0033] (Fig. 5B, middle panel). Other forward-fraction epochs did not show significant within-session trends (all Holm-corrected p > 0.05). Path-speed increased later within sessions at the pre-air-on-midpoint epoch [β = 4.63 cm/s per 10 min, SE = 0.42, t(28201.2) = 11.14, Holm-corrected p < 0.001]. No other path-speed epoch showed a significant within-session trend (all Holm-corrected p > 0.05). Since speed-specific within-session effect was limited to a single epoch, it was treated as supportive rather than central to the interpretation.

Together, the exposure-session and within-session-time analyses indicate that repeated air training sharpened the temporal organization of locomotion around air delivery. Across training sessions, locomotor engagement and forward-directed movement declined during baseline and air-off periods, whereas early air-on forward locomotion was preserved or enhanced. Within sessions, effects were more selective, indicating that some baseline and recovery-related locomotor measures declined later within individual sessions, while most air-associated epochs remained relatively stable.

### Tone-air pairing structured locomotion across the cue-air cycle

For the tone-air-training phase, we examined whether tone-air pairing organized locomotor behavior across the full cue-air cycle. Each tone-air cycle was represented as an ordered sequence of 1-s epoch windows: pre-tone-on, post-tone-on, pre-air-on, post-air-on, pre-tone-off, post-tone-off, pre-air-on-midpoint, post-air-on-midpoint, pre-air-off, post-air-off, pre-air-off-midpoint, post-air-off-midpoint, and the next pre-tone-on window (Fig. 6A-B). This analysis included 5 animals, 49 animal-day tone-air training sessions, 1,674 tone-air cycles, and 21,762 epoch observations.

**Figure 6.**
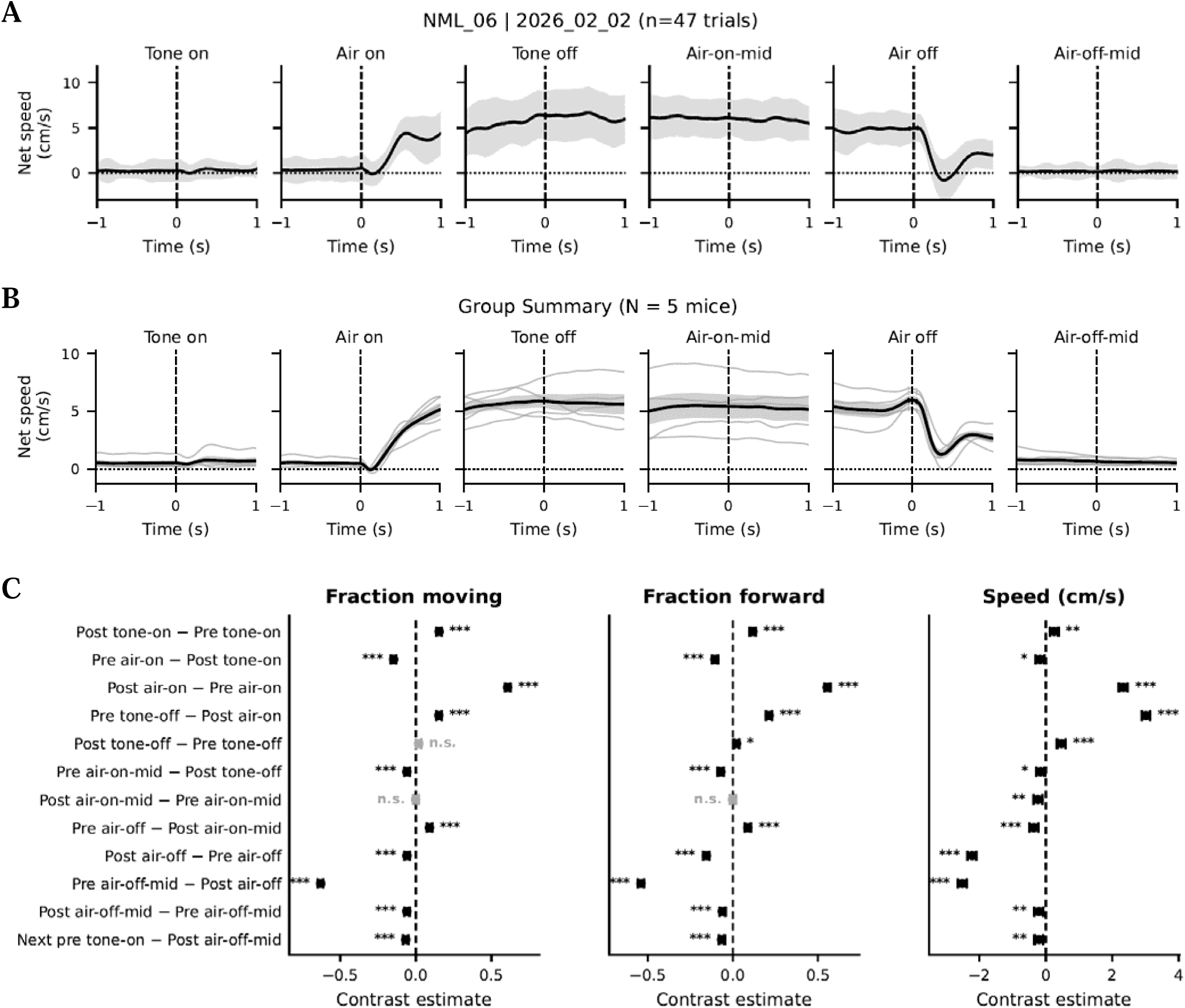
Tone-air training structures locomotion across the full cue-air cycle. **A.** Representative event-aligned net-speed traces from one mouse and one session during the tone-air-training phase. Traces are aligned to tone onset, air onset, tone offset, air-on midpoint, air offset, and air-off midpoint. The black line shows the mean net-speed trace across tone-air cycles (n = 47 trials) and gray shading shows variability across cycles. Dashed vertical lines indicate the aligned event time, and dotted horizontal lines indicate zero net speed. **B.** Group-level event-aligned net-speed traces across animals. Thin gray lines show individual animal means, the black line shows the group mean, and gray shading shows standard error around the group mean. **C.** Model-based adjacent contrasts across the ordered tone-air cycle for fraction moving, fraction forward, and path speed. Positive and negative values indicate increases and decreases in the locomotor measure across the specified transition respectively. Points show contrast estimates and horizontal bars show 95% confidence intervals. Black and gray points indicate statistically significant and non-significant planned contrasts respectively. All p values were Holm corrected. * p < 0.05, ** p < 0.01, *** p < 0.001.

Linear mixed-effects models were fit to the actual window values, with tone-air cycle epoch, tone-air-training session, within-session time, and their interactions included as fixed effects [outcome ∼ tone_air_cycle_epoch × tone_air_session_c + tone_air_cycle_epoch × cycle_session_10m_c + (1 | animal) + (1 | animal_day) + (1 | cycle_id)]. Random intercepts were included for animal, animal-day/session, and tone-air cycle identity. Model-based adjacent contrasts were then estimated at the mean tone-air training session and mean within-session time to test locomotor changes across successive cue-air cycle epochs. Contrast p-values were corrected across all displayed adjacent contrasts within each outcome using the Holm method.

Tone onset produced significant locomotor state modulation before air delivery. Fraction moving increased from the pre-tone-on to post-tone-on window [β = 0.154, SE = 0.009, t(20088.0) = 16.96, Holm-corrected p < 0.001] (Fig. 6C, left panel). However, fraction moving then decreased from the post-tone-on to pre-air-on window [β = −0.147, SE = 0.009, t(20088.0) = −16.12, Holm-corrected p < 0.001], indicating that the tone-evoked increase was transient rather than a sustained ramp toward air onset. A similar pattern was observed for forward locomotor fraction. Forward fraction increased after tone onset [β = 0.117, SE = 0.009, t(20088.0) = 13.06, Holm-corrected p < 0.001], but decreased during the tone-to-air interval before air onset [β = −0.105, SE = 0.009, t(20088.0) = −11.68, Holm-corrected p < 0.001] (Fig. 6C, middle panel). Path speed also increased after tone onset [β = 0.248 cm/s, SE = 0.067, t(20088.0) = 3.71, Holm-corrected p = 0.0012] and then decreased during the tone-to-air interval [β = −0.173 cm/s, SE = 0.067, t(20088.0) = −2.59, Holm-corrected p = 0.019] (Fig. 6C, right panel). Thus, tone onset significantly modulated locomotor behavior before air delivery, but this modulation was transient.

Air onset produced the dominant locomotor transition in the cue-air cycle. Fraction moving increased strongly from pre-air-on to post-air-on [β = 0.607, SE = 0.009, t(20088.0) = 66.67, Holm-corrected p < 0.001], and forward locomotor fraction showed a similarly large increase after air onset [β = 0.554, SE = 0.009, t(20088.0) = 61.61, Holm-corrected p < 0.001]. Path speed also increased strongly after air onset [β = 2.337 cm/s, SE = 0.067, t(20088.0) = 34.99, Holm-corrected p < 0.001]. Locomotion continued to increase during the early air-on period leading up to tone offset. Fraction moving increased from post-air-on to pre-tone-off [β = 0.152, SE = 0.009, t(20088.0) = 16.72, Holm-corrected p < 0.001], forward fraction increased over the same interval [β = 0.213, SE = 0.009, t(20088.0) = 23.70, Holm-corrected p < 0.001], and path speed increased further [β = 3.015 cm/s, SE = 0.067, t(20088.0) = 45.14, Holm-corrected p < 0.001] (Fig. 6C).

Tone offset produced a more selective effect. Fraction moving showed only a small increase at tone offset that did not survive Holm correction [β = 0.019, SE = 0.009, t(20088.0) = 2.05, Holm-corrected p = 0.080]. In contrast, forward locomotor fraction increased modestly at tone offset [β = 0.022, SE = 0.009, t(20088.0) = 2.46, Holm-corrected p = 0.028], and path speed increased more clearly [β = 0.470 cm/s, SE = 0.067, t(20088.0) = 7.04, Holm-corrected p < 0.001]. After tone offset, locomotor measures decreased during the progression toward the air-on midpoint. Fraction moving decreased from post-tone-off to pre-air-on-midpoint [β = −0.060, SE = 0.009, t(20088.0) = −6.56, Holm-corrected p < 0.001], forward fraction decreased over the same interval [β = −0.070, SE = 0.009, t(20088.0) = −7.81, Holm-corrected p < 0.001], and path speed also decreased [β = −0.160 cm/s, SE = 0.067, t(20088.0) = −2.40, Holm-corrected p = 0.019] (Fig. 6C).

At the air-on midpoint transition, fraction moving and forward fraction were stable, whereas speed decreased. Fraction moving and forward fraction did not change significantly from pre-air-on-midpoint to post-air-on-midpoint (both Holm-corrected p > 0.05). In contrast, path speed decreased across the air-on midpoint transition [β = −0.239 cm/s, SE = 0.067, t(20088.0) = −3.58, Holm-corrected p = 0.0018]. During the late air-on period leading toward air offset, fraction moving increased [β = 0.090, SE = 0.009, t(20088.0) = 9.86, Holm-corrected p < 0.001], forward fraction increased [β = 0.088, SE = 0.009, t(20088.0) = 9.82, Holm-corrected p < 0.001], whereas path speed decreased modestly [β = −0.361 cm/s, SE = 0.067, t(20088.0) = −5.41, Holm-corrected p < 0.001]. Thus, the later air-on period maintained high locomotor engagement and forward-directed movement, even as movement speed began to decline before air offset (Fig. 6C).

Air offset produced a strong reduction in locomotor output. Fraction moving decreased after air offset [β = −0.059, SE = 0.009, t(20088.0) = −6.49, Holm-corrected p < 0.001], followed by a large decrease during early air-off recovery [β = −0.629, SE = 0.009, t(20088.0) = −69.08, Holm-corrected p < 0.001]. Fraction moving continued to decrease across the air-off midpoint transition [β = −0.060, SE = 0.009, t(20088.0) = −6.61, Holm-corrected p < 0.001] and decreased further from the post-air-off-midpoint window to the next pre-tone-on baseline [β = −0.067, SE = 0.009, t(20088.0) = −7.38, Holm-corrected p < 0.001]. Forward locomotor fraction showed the same pattern, decreasing after air offset [β = −0.155, SE = 0.009, t(20088.0) = −17.20, Holm-corrected p < 0.001], declining strongly during early air-off recovery [β = −0.539, SE = 0.009, t(20088.0) = −59.89, Holm-corrected p < 0.001], decreasing across the air-off midpoint transition [β = −0.062, SE = 0.009, t(20088.0) = −6.85, Holm-corrected p < 0.001], and decreasing further toward the next pre-tone-on baseline [β = −0.066, SE = 0.009, t(20088.0) = −7.29, Holm-corrected p < 0.001]. Path speed also decreased sharply after air offset [β = −2.218 cm/s, SE = 0.067, t(20088.0) = −33.20, Holm-corrected p < 0.001] and during early air-off recovery [β = −2.512 cm/s, SE = 0.067, t(20088.0) = −37.61, Holm-corrected p < 0.001]. Smaller but significant decreases in path speed were also observed across the air-off midpoint transition [β = −0.209 cm/s, SE = 0.067, t(20088.0) = −3.12, Holm-corrected p = 0.0071] and from the post-air-off-midpoint window to the next pre-tone-on baseline [β = −0.207 cm/s, SE = 0.067, t(20088.0) = −3.10, Holm-corrected p = 0.0071] (Fig. 6C).

Together, these results show that the tone-air cycle strongly structured locomotor behavior. Tone onset produced an early but transient locomotor modulation before air delivery. Air onset produced the dominant increase in locomotor engagement, forward locomotion, and speed. During the air-on period, locomotor engagement and forward-directed movement remained high, while speed showed more fine-scale modulation across midpoint and late air-on transitions. Air offset initiated a strong recovery toward baseline, with robust decreases in movement probability, forward-directed locomotion, and speed. The tone-air cycle models explained a large proportion of variance across the three primary locomotor outcomes. Marginal R² values were 0.617 for fraction moving, 0.614 for forward fraction, and 0.581 for path speed. Conditional R² values were 0.643, 0.650, and 0.650, respectively. Thus, the fixed effects of tone-air cycle epoch, training session, within-session time, and their interactions captured a substantial portion of behavioral variance.

### Tone-air cycle organization varied with within-session time but showed limited progression across training sessions

We next assessed whether locomotor organization across the tone-air cycle changed across tone-air training sessions and across time within each session. Using the same tone-air cycle models described above, model-based marginal trends were estimated separately for each tone-air cycle epoch. Training-session trends tested whether each epoch changed across repeated tone-air training sessions while holding within-session time at its mean. Within-session-time trends tested whether each epoch changed later within individual sessions while holding tone-air training session at its mean. Because epoch-specific training-session trends did not provide strong evidence for a consistent monotonic progression across tone-air training days, the main follow-up analysis focused on within-session-time trends. For the within-session trend analysis shown in Figure 7, p-values were Holm-corrected across epoch-specific slopes within each outcome.

**Figure 7.**
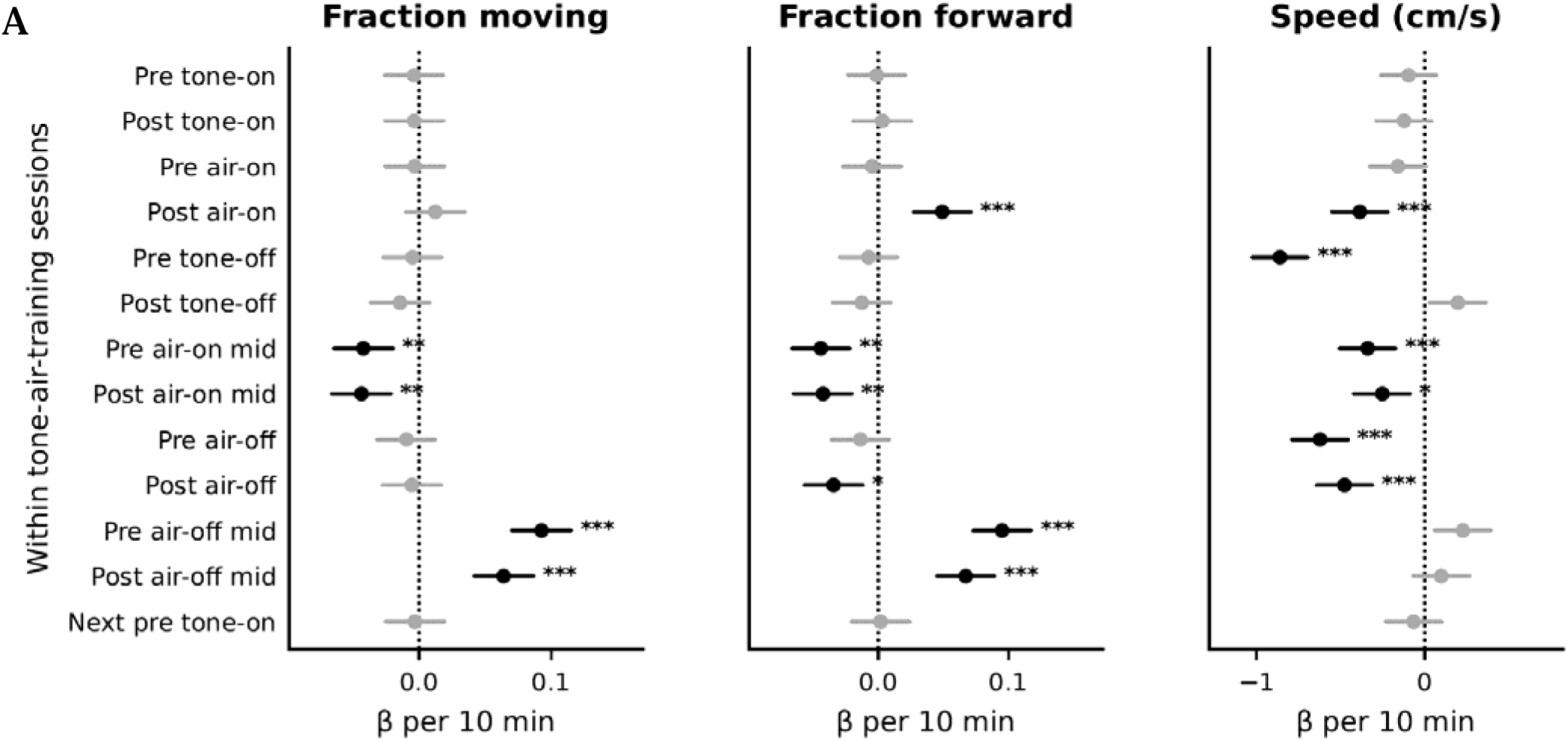
Within-session changes in locomotion across the full cue-air cycle. **A.** Model-estimated within-session-time trends for each tone-air cycle epoch during tone-air training. Slopes are expressed as β per 10 min and were estimated at the mean tone-air training session. Points show model-estimated slopes and horizontal bars show 95% confidence intervals. The dotted vertical line indicates zero change. Negative values indicate decreases later within the session, whereas positive values indicate increases later within the session. Black points indicate significant slopes and gray points indicate non-significant slopes. All p values were Holm corrected. * p < 0.05, ** p < 0.01, *** p < 0.001.

Within-session-time effects showed a clear epoch-dependent structure. For fraction moving, cue-related and air-onset epochs showed weak or nonsignificant within-session trends. Fraction moving did not change significantly later within sessions at pre-tone-on, post-tone-on, pre-air-on, or post-air-on (all Holm-corrected p > 0.05). However, fraction moving decreased later within sessions around the air-on midpoint, including pre-air-on midpoint [β = −0.042 per 10 min, SE = 0.011, t(21054.9) = −3.71, Holm-corrected p = 0.0021] and post-air-on midpoint [β = −0.044 per 10 min, SE = 0.011, t(21054.9) = −3.83, Holm-corrected p = 0.0014]. In contrast, fraction moving increased later within sessions during air-off recovery, including pre-air-off midpoint [β = 0.093 per 10 min, SE = 0.011, t(21054.9) = 8.11, Holm-corrected p < 0.001] and post-air-off midpoint [β = 0.064 per 10 min, SE = 0.011, t(21054.9) = 5.60, Holm-corrected p < 0.001]. The next pre-tone-on window did not show a significant within-session trend (Holm-corrected p > 0.05).

Forward locomotor fraction showed a similar but not identical within-session pattern. Forward fraction increased later within sessions immediately after air onset [post-air-on: β = 0.049 per 10 min, SE = 0.011, t(20895.5) = 4.35, Holm-corrected p < 0.001]. In contrast, forward fraction decreased around the air-on midpoint, including pre-air-on midpoint [β = −0.044 per 10 min, SE = 0.011, t(20895.5) = −3.86, Holm-corrected p = 0.0011] and post-air-on midpoint [β = −0.042 per 10 min, SE = 0.011, t(20895.5) = −3.72, Holm-corrected p = 0.0018]. Forward fraction also decreased later within sessions after air offset [post-air-off: β = −0.034 per 10 min, SE = 0.011, t(20895.5) = −3.01, Holm-corrected p = 0.0207]. During air-off recovery, forward fraction increased later within sessions at pre-air-off midpoint [β = 0.095 per 10 min, SE = 0.011, t(20895.5) = 8.40, Holm-corrected p < 0.001] and post-air-off midpoint [β = 0.067 per 10 min, SE = 0.011, t(20895.5) = 5.94, Holm-corrected p < 0.001]. Cue-related baseline epochs and the next pre-tone-on window did not show significant corrected within-session trends.

Path speed also showed strong epoch-dependent within-session modulation. Speed decreased later within sessions at post-air-on [β = −0.386 cm/s per 10 min, SE = 0.085, t(20079.2) = −4.53, Holm-corrected p < 0.001], pre-tone-off [β = −0.860 cm/s per 10 min, SE = 0.085, t(20079.2) = −10.10, Holm-corrected p < 0.001], pre-air-on midpoint [β = −0.340 cm/s per 10 min, SE = 0.085, t(20079.2) = −3.99, Holm-corrected p < 0.001], post-air-on midpoint [β = −0.253 cm/s per 10 min, SE = 0.085, t(20079.2) = −2.97, Holm-corrected p = 0.0240], pre-air-off [β = −0.623 cm/s per 10 min, SE = 0.085, t(20079.2) = −7.31, Holm-corrected p < 0.001], and post-air-off [β = −0.478 cm/s per 10 min, SE = 0.085, t(20079.2) = −5.61, Holm-corrected p < 0.001]. Other path-speed epochs did not show significant corrected within-session trends (Holm-corrected p > 0.05).

These analyses indicate that tone-air cycle organization was modulated more clearly by within-session time than by progression across tone-air training sessions. Later within sessions, locomotor engagement and forward locomotion decreased around the air-on midpoint but increased during air-off recovery, while path speed declined during several air-associated epochs.

## Discussion

In this study, we used a wheel-based head-fixed locomotion paradigm to examine how spontaneous and stimulus-associated locomotor behavior becomes organized across repeated wheel exposure, air training, and tone-air training. Encoder-derived wheel signals were used to quantify locomotor engagement, movement direction, and movement magnitude as fraction moving, forward locomotor fraction, and path speed. These measures were analyzed across whole sessions, within-session time, and event-aligned epoch windows using linear mixed-effects models. Several main findings emerged. First, repeated head-fixed wheel exposure increased spontaneous locomotor engagement, forward-directed movement, and speed, and also reorganized how speed unfolded within individual sessions. Second, red LED-defined timing events during repeated exposure were not fully behaviorally neutral: LED onset reduced forward locomotor fraction and path speed, and red LED-on-associated modulation became stronger across repeated exposure. Third, air delivery produced robust locomotor state transitions, with air onset rapidly increasing movement, forward locomotion, and speed, and air offset initiating recovery toward a low pre-air baseline. Fourth, across the progressive air-training sequence, baseline and air-off locomotor activity decreased, whereas early air-on forward locomotion was preserved or enhanced, resulting in greater differentiation between air-associated and non-air locomotor states. Finally, during tone-air training, tone onset produced a transient locomotor modulation before air delivery, whereas air onset remained the dominant locomotor transition. Tone-air cycle organization was shaped more clearly by within-session time than by progressive changes across tone-air training days. These findings show that locomotor behavior in head-fixed mice is progressively organized across repeated exposure, strongly structured by air-evoked state transitions, and modestly modulated by a pre-air tone cue within the cue-air cycle.

The increase in overall spontaneous locomotion across repeated head-fixed wheel exposure, together with differential within-session organization, indicates that locomotor behavior became progressively more structured across days. Across sessions, mice showed greater locomotor engagement, forward-directed movement, and speed, suggesting that they became more willing or able to use the wheel in the head-fixed context. However, within individual sessions, locomotor engagement declined over time, consistent with intrasession habituation as described in freely moving rodents (Bolivar, 2009; Leussis & Bolivar, 2006). In contrast, speed showed a different exposure-dependent within-session pattern: early in exposure, speed declined across the session, whereas later in exposure, speed increased across the session. One possibility is that early sessions were dominated by initial arousal or escape-like locomotor attempts that declined within the session, whereas later sessions reflected greater familiarity with the wheel interface consistent with less frequent but faster movement later in the session. This interpretation is consistent with open-field and hole-board studies showing that repeated exposure can reorganize exploratory and locomotor patterns rather than simply reduce activity (Bolivar et al., 2000; Brown & Nemes, 2008). It is also consistent with head-fixed habituation work showing that repeated training can reduce stress-related physiological responses and alter locomotor behavior across days (Juczewski et al., 2020).

The finding that red LED onset reduced forward locomotor fraction and path speed indicates that LED-defined timing events were not fully behaviorally neutral during repeated exposure. This is consistent with prior findings in rats (Nikbakht & Diamond, 2021) and is important because LEDs are often treated primarily as synchronization markers or task-timing signals, but an abrupt visual onset can itself become a sensory event that perturbs ongoing behavior (Keller et al., 2012; Niell & Stryker, 2010; Saleem et al., 2013). Although mice are less sensitive to long-wavelength light than to shorter wavelengths, work in rats demonstrates that red light can support visual discrimination and therefore should not be assumed to be behaviorally invisible (Nikbakht & Diamond, 2021). The progressive strengthening of the red-LED-on-associated reduction in forward locomotion and speed indicates that the LED-associated behavioral effect changed across exposure. However, the mechanism underlying this effect remains uncertain. Because visual processing is strongly coupled to locomotor state and visuomotor experience, the LED-on-associated reduction may reflect an interaction between visual onset and ongoing wheel running (Attinger et al., 2017). These results emphasize that synchronization cues in head-fixed behavioral assays should be validated behaviorally, especially when the same animals are later tested with explicit sensory cues.

Air delivery organized locomotion as a robust sensorimotor state transition, and locomotor activity became increasingly differentiated between air-associated and non-air periods across the progressive training sequence. The rapid increase in movement probability, forward locomotor fraction, and path speed after air onset supports the central logic of the air-induced running (AIR) paradigm: a brief air stream can reliably shift head-fixed mice from low locomotor engagement into a structured running state. This is consistent with our earlier AIR-task work on a non-motorized conveyor belt/treadmill, where head-fixed mice learned to run in response to air delivery and reduce locomotion after air termination (Inayat et al., 2026; Inayat, McAllister, Chang, et al., 2023; Inayat, McAllister, Whishaw, et al., 2023), as well as our AIR-Wheel platform study showing locomotion-on-demand with air (Paranjape et al., 2026). The present results extend these prior findings by showing that air delivery does not merely increase movement magnitude; it organizes movement direction and locomotor state across the entire air-on/air-off cycle. This interpretation is also consistent with broader head-fixed mouse literature showing that locomotion and arousal are closely coupled and that externally delivered sensory events, including air puffs, can shift behavioral and cortical state (Hérent et al., 2020; Vinck et al., 2015). Importantly, repeated air training did not globally increase locomotion. Instead, baseline and air-off locomotor activity declined across training while early air-on forward locomotion was preserved or enhanced, suggesting that mice adjusted locomotion to better separate air-associated running from non-air baseline or recovery periods. However, because the programmed running-distance criterion increased during shaping and all shaping sessions were included in the longitudinal air-training analyses, changes across air-training sessions may reflect both repeated experience and changes in task demand. Together, these findings support air-induced running as a useful locomotion-on-demand paradigm for studying externally triggered state transitions under head fixation.

The absence of a pre-air anticipatory increase in locomotion indicates that, during air training, locomotor output was primarily driven by air delivery itself rather than by temporal prediction of the next air onset. This differs from delay eyeblink conditioning, in which repeated pairing of a conditioned stimulus with a periocular air puff produces an adaptively timed eyelid response that develops before and peaks near the expected air-puff onset (Heiney et al., 2014; Koekkoek et al., 2003; Ten Brinke et al., 2017). Thus, the repeated timing of air delivery alone was insufficient to produce a comparable anticipatory increase in wheel locomotion. However, the absence of a locomotor ramp does not exclude anticipation expressed through other measures, such as eyelid, pupil, facial, or postural responses.

During tone-air training, tone onset produced a measurable but transient locomotor modulation before air delivery, whereas air onset remained the dominant locomotor transition. This pattern suggests that the auditory cue was detected in the cue-air cycle, but it did not produce a sustained anticipatory ramp in wheel locomotion before air onset. In Pavlovian conditioning studies, auditory cues can predict outcomes and modulate behavioral and physiological responses, including licking, pupil-linked arousal, and conditioned motor responses (Albergaria et al., 2018; Hegedüs et al., 2021; Yamada & Toda, 2022). However, the present results suggest that, in the air-induced running context, the tone produced only modest control over wheel locomotion compared with the strong sensorimotor effect of air delivery itself. The lack of clear progressive strengthening across tone-air training days may indicate that the tone-air training period was not long enough to produce stronger anticipatory locomotion, or that cue-related learning may have expressed in other behavioral channels such as pupil size, facial motion, posture, or paw kinematics. The stronger within-session modulation further suggests that cue-air locomotor organization depends on the animal’s current behavioral state, including arousal, fatigue, and recent air-evoked running history. Thus, tone onset should be interpreted as a cue that modestly modulated the locomotor state.

Several limitations should be considered. First, the present analyses were based primarily on encoder-derived wheel motion, which provides precise measures of locomotor engagement, direction, and speed but does not fully capture the posture, limb, facial, ocular, or arousal-related components of behavior. Therefore, changes interpreted here as locomotor organization may reflect a combination of motor coordination, arousal, stress adaptation, sensory orienting, and task-state regulation. Second, the red LED used for timing and synchronization was not behaviorally neutral, emphasizing that sensory timing cues in head-fixed preparations should be validated rather than treated as passive markers. Third, although tone onset produced measurable locomotor modulation before air delivery, the cue effect was transient and modest relative to the air-evoked response, suggesting that encoder-derived wheel motion may underestimate cue-related learning that may be expressed through other behavioral channels. Future work should combine wheel signals with multi-view video-based kinematics, pupil and facial-motion measures, physiological arousal markers, and simultaneous neural recordings to determine how repeated exposure, air delivery, and predictive cues reorganize sensorimotor and brain-state dynamics. Additional experiments varying cue modality, cue-air interval, air intensity, and training duration will also help distinguish sensory orienting from learned prediction. Overall, these findings establish the wheel-based air-induced running paradigm as a useful platform for quantifying how head-fixed mice transition from spontaneous locomotion to externally triggered and cue-modulated behavioral states.

## Declarations

### Ethics approval

All animal procedures were performed in compliance with protocols approved by the Institutional Animal Care and Use Committee (IACUC) of the University of Nevada, Las Vegas, and were conducted in accordance with the guidelines for the ethical use of animals established by the National Institutes of Health and relevant institutional regulations.

### Consent to participate

Not applicable.

### Consent for publication

Not applicable.

### Availability of data and materials

Behavioral data generated during the current study, including the MAT files for all five animals with the original date-based folder structure preserved are available through the associated OSF project https://osf.io/jrb2p/overview.

### Code availability

Custom Python code used for behavioral epoch extraction, wheel-encoder analysis, locomotor-state classification, data visualization, statistical modeling, and generation of the figures reported in this study is publicly available at: https://github.com/neuromomentumlab/AIR_Wheel_Locomotor_Organization

### Authors’ Contributions

**T.M.G.**: Conceptualization, Investigation, Data curation, Formal analysis, Visualization, Writing: original draft, Writing: review and editing.

**P.S.P.**: Methodology, Software, Investigation, Data curation, Formal analysis, Validation, Writing: review and editing.

**S.I.**: Conceptualization, Methodology, Software, Formal analysis, Visualization, Supervision, Project administration, Resources, Funding acquisition, Writing: original draft, Writing: review and editing.

### Open Practices Statement

The behavioral data supporting this study are available through the Open Science Framework at https://osf.io/jrb2p/overview. The analysis code is available through the AIR Wheel Locomotor Organization repository at https://github.com/neuromomentumlab/AIR_Wheel_Locomotor_Organization. The study and analyses were not preregistered.

## Acknowledgements

We thank the animal care staff at the University of Nevada, Las Vegas for their support and assistance with animal husbandry. We thank Maryam Laleka and Juliette Brinkman for their help in animal handling and data collection.

## References

Abramson, S., Kraus, B. J., White, J. A., Hasselmo, M. E., Derdikman, D., & Morris, G. (2023). Flexible coding of time or distance in hippocampal cells. eLife, 12, e83930. 10.7554/eLife.83930

Albergaria, C., Silva, N. T., Pritchett, D. L., & Carey, M. R. (2018). Locomotor activity modulates associative learning in mouse cerebellum. Nature Neuroscience, 21(5), 725–735. 10.1038/s41593-018-0129-x

Allen, G. L., Kirasic, K. C., Rashotte, M. A., & Haun, D. B. (2004). Aging and path integration skill: Kinesthetic and vestibular contributions to wayfinding. Percept Psychophys, 66(1), 170–179.

Attinger, A., Wang, B., & Keller, G. B. (2017). Visuomotor Coupling Shapes the Functional Development of Mouse Visual Cortex. Cell, 169(7), 1291–1302.e14. 10.1016/j.cell.2017.05.023

Aydin, C., Couto, J., Giugliano, M., Farrow, K., & Bonin, V. (2018). Locomotion modulates specific functional cell types in the mouse visual thalamus. Nat Commun, 9(1), 4882. 10.1038/s41467-018-06780-3

Bergmann, R., Sehara, K., Dominiak, S. E., Kremkow, J., Larkum, M. E., & Sachdev, R. N. S. (2022). Coordination between Eye Movement and Whisking in Head-Fixed Mice Navigating a Plus Maze. Eneuro, 9(4), ENEURO.0089-22.2022. 10.1523/ENEURO.0089-22.2022

Bolivar, V. J. (2009). Intrasession and Intersession Habituation in Mice: From Inbred Strain Variability to Linkage Analysis. Neurobiology of Learning and Memory, 92(2), 206–214. 10.1016/j.nlm.2009.02.002

Bolivar, V. J., Caldarone, B. J., Reilly, A. A., & Flaherty, L. (2000). Habituation of activity in an open field: A survey of inbred strains and F1 hybrids. Behavior Genetics, 30(4), 285–293. 10.1023/a:1026545316455

Brown, G. R., & Nemes, C. (2008). The exploratory behaviour of rats in the hole-board apparatus: Is head-dipping a valid measure of neophilia? Behavioural Processes, 78(3), 442–448. 10.1016/j.beproc.2008.02.019

Carlsen, E. M. M., Nedergaard, M., & Rasmussen, R. N. (2022). Versatile treadmill system for measuring locomotion and neural activity in head-fixed mice. STAR Protocols, 3(4), 101701. 10.1016/j.xpro.2022.101701

Chen, G., King, J. A., Lu, Y., Cacucci, F., & Burgess, N. (2018). Spatial cell firing during virtual navigation of open arenas by head-restrained mice. Elife, 7. (29911974). 10.7554/eLife.34789

Clancy, K. B., Orsolic, I., & Mrsic-Flogel, T. D. (2019). Locomotion-dependent remapping of distributed cortical networks. Nat Neurosci, 22(5), 778–786. (30858604). 10.1038/s41593-019-0357-8

Dombeck, D. A., Khabbaz, A. N., Collman, F., Adelman, T. L., & Tank, D. W. (2007). Imaging large-scale neural activity with cellular resolution in awake, mobile mice. Neuron, 56(1), 43–57. (17920014). 10.1016/j.neuron.2007.08.003

Harvey, C. D., Collman, F., Dombeck, D. A., & Tank, D. W. (2009). Intracellular dynamics of hippocampal place cells during virtual navigation. Nature, 461(7266), 941–946. 10.1038/nature08499

Hegedüs, P., Heckenast, J., & Hangya, B. (2021). Differential recruitment of ventral pallidal e-types by behaviorally salient stimuli during Pavlovian conditioning. iScience, 24(4), 102377. 10.1016/j.isci.2021.102377

Heiney, S. A., Wohl, M. P., Chettih, S. N., Ruffolo, L. I., & Medina, J. F. (2014). Cerebellar-dependent expression of motor learning during eyeblink conditioning in head-fixed mice. J Neurosci, 34(45), 14845–14853. (25378152). 10.1523/jneurosci.2820-14.2014

Hérent, C., Diem, S., Fortin, G., & Bouvier, J. (2020). Absent phasing of respiratory and locomotor rhythms in running mice. eLife, 9, e61919. 10.7554/eLife.61919

Inayat, S., McAllister, B. B., Chang, H., Lacoursiere, S. G., Whishaw, I. Q., Sutherland, R. J., & Mohajerani, M. H. (2023). Weak-hyperactive hippocampal CA1 neurons in the prodromal stage of Alzheimer’s disease in hybrid *App*NL-G-F/NL-G-F × *Thy1*-GCaMP6s+/− mice suggest disrupted plasticity. Neurobiology of Aging, 130, 154–171. 10.1016/j.neurobiolaging.2023.06.002

Inayat, S., McAllister, B. B., Whishaw, I. Q., & Mohajerani, M. H. (2023). Hippocampal conjunctive and complementary CA1 populations relate sensory events to movement. iScience, 26(4), 106481. 10.1016/j.isci.2023.106481

Inayat, S., McAllister, B. B., Whishaw, I. Q., & Mohajerani, M. H. (2026). Distinct neural signatures of hippocampal population dynamics during locomotion-in-place. Scientific Reports, 16(1), 10372. 10.1038/s41598-026-41049-6

Jordan, J. T., McDermott, K. D., Frechou, M. A., Shtrahman, M., & Gonçalves, J. T. (2021). Treadmill-based task for assessing spatial memory in head-fixed mice. STAR Protocols, 2(3), 100770. 10.1016/j.xpro.2021.100770

Juczewski, K., Koussa, J. A., Kesner, A. J., Lee, J. O., & Lovinger, D. M. (2020). Stress and behavioral correlates in the head-fixed method: Stress measurements, habituation dynamics, locomotion, and motor-skill learning in mice. Scientific Reports, 10(1), 12245. 10.1038/s41598-020-69132-6

Kay, K., & Frank, L. M. (2019). Three brain states in the hippocampus and cortex. Hippocampus, 29(3), 184–238. (29722465). 10.1002/hipo.22956

Keller, G. B., Bonhoeffer, T., & Hübener, M. (2012). Sensorimotor mismatch signals in primary visual cortex of the behaving mouse. Neuron, 74(5), 809–815. 10.1016/j.neuron.2012.03.040

Koekkoek, S. K. E., Hulscher, H. C., Dortland, B. R., Hensbroek, R. A., Elgersma, Y., Ruigrok, T. J. H., & De Zeeuw, C. I. (2003). Cerebellar LTD and learning-dependent timing of conditioned eyelid responses. Science, 301(5640), 1736–1739. 10.1126/science.1088383

Kraus, B. J., Robinson, R. J., 2nd, White, J. A., Eichenbaum, H., & Hasselmo, M. E. (2013). Hippocampal “time cells”: Time versus path integration. Neuron, 78(6), 1090–1101. (23707613). 10.1016/j.neuron.2013.04.015

Leussis, M. P., & Bolivar, V. J. (2006). Habituation in rodents: A review of behavior, neurobiology, and genetics. Neuroscience and Biobehavioral Reviews, 30(7), 1045–1064. 10.1016/j.neubiorev.2006.03.006

Montero-Odasso, M. M., Sarquis-Adamson, Y., Speechley, M., Borrie, M. J., Hachinski, V. C., Wells, J., Riccio, P. M., Schapira, M., Sejdic, E., Camicioli, R. M., Bartha, R., McIlroy, W. E., & Muir-Hunter, S. (2017). Association of Dual-Task Gait With Incident Dementia in Mild Cognitive Impairment: Results From the Gait and Brain Study. JAMA Neurology, 74(7), 857–865. 10.1001/jamaneurol.2017.0643

Musall, S., Kaufman, M. T., Juavinett, A. L., Gluf, S., & Churchland, A. K. (2019). Single-trial neural dynamics are dominated by richly varied movements. Nat Neurosci, 22(10), 1677–1686. (31551604). 10.1038/s41593-019-0502-4

Nakagawa, S., Johnson, P. C. D., & Schielzeth, H. (2017). The coefficient of determination R2 and intra-class correlation coefficient from generalized linear mixed-effects models revisited and expanded. Journal of the Royal Society, Interface, 14(134), 20170213. 10.1098/rsif.2017.0213

Niell, C. M., & Stryker, M. P. (2010). Modulation of visual responses by behavioral state in mouse visual cortex. Neuron, 65(4), 472–479. (20188652). 10.1016/j.neuron.2010.01.033

Nikbakht, N., & Diamond, M. E. (2021). Conserved visual capacity of rats under red light. eLife, 10, e66429. 10.7554/eLife.66429

Paranjape, P. S., Ghohaki, T. M., & Inayat, S. (2026). A transparent wheel-based platform for locomotion-on-demand and multi-view body and facial kinematics in head-fixed mice. Scientific Reports. 10.1038/s41598-026-52322-z

Saleem, A. B., Ayaz, A., Jeffery, K. J., Harris, K. D., & Carandini, M. (2013). Integration of visual motion and locomotion in mouse visual cortex. Nature Neuroscience, 16(12), 1864–1869. 10.1038/nn.3567

Takehara, K., Kawahara, S., & Kirino, Y. (2003). Time-dependent reorganization of the brain components underlying memory retention in trace eyeblink conditioning. J Neurosci, 23(30), 9897–9905. (14586019).

Ten Brinke, M. M., Heiney, S. A., Wang, X., Proietti-Onori, M., Boele, H.-J., Bakermans, J., Medina, J. F., Gao, Z., & De Zeeuw, C. I. (2017). Dynamic modulation of activity in cerebellar nuclei neurons during pavlovian eyeblink conditioning in mice. eLife, 6, e28132. 10.7554/eLife.28132

Turner, K. L., Gheres, K. W., & Drew, P. J. (2023). Relating Pupil Diameter and Blinking to Cortical Activity and Hemodynamics across Arousal States. The Journal of Neuroscience, 43(6), 949– 964. 10.1523/JNEUROSCI.1244-22.2022

Vinck, M., Batista-Brito, R., Knoblich, U., & Cardin, J. A. (2015). Arousal and locomotion make distinct contributions to cortical activity patterns and visual encoding. Neuron, 86(3), 740–754. 10.1016/j.neuron.2015.03.028

Wood, R. A., Bauza, M., Krupic, J., Burton, S., Delekate, A., Chan, D., & O’Keefe, J. (2018). The honeycomb maze provides a novel test to study hippocampal-dependent spatial navigation. Nature, 554(7690), 102–105. (29364869). 10.1038/nature25433

Yamada, K., & Toda, K. (2022). Pupillary dynamics of mice performing a Pavlovian delay conditioning task reflect reward-predictive signals. Frontiers in Systems Neuroscience, 16, 1045764. 10.3389/fnsys.2022.1045764

